# Structural Polymorphism Modulates Surface Diffusion and Secondary Nucleation on Amyloid-β Fibrils: Insights From Molecular Dynamics Simulations

**DOI:** 10.64898/2026.12.29.777259

**Authors:** Guan-Fang Wang, Omkar Singh, Min-Yeh Tsai

## Abstract

Amyloid fibril surfaces catalyze secondary nucleation by providing an interface for monomer adsorption, diffusion, and conformational reorganization. Despite the structural diversity of amyloid fibrils, how fibril polymorphism regulates these surface-mediated processes remains poorly understood. Here, using coarse-grained molecular dynamics simulations with the OpenAWSEM model, we investigate the adsorption and lateral diffusion of Aβ42 monomers on U-shaped fibrils and compare their dynamics with those on S-shaped fibrils. We find that fibril architecture modulates both the accessible orientational configurations and the mobility of adsorbed monomers. Whereas monomers on the S-shaped fibril predominantly adopt parallel and perpendicular orientations, the U-shaped fibril additionally accommodates intermediate orientations, giving rise to a broader orientational ensemble. Monomer mobility also varies between the N-terminal and C-terminal fibril surfaces, with slower diffusion generally associated with greater geometrical surface roughness. Remarkably, monomers with similar orientations can exhibit markedly different diffusion coefficients, accompanied by distinct spatial organizations of residue-level interfacial contacts. These observations motivate a Dynamic Contact Friction Model (DCFM), in which surface diffusion is described as stochastic molecular displacement coupled to successive contact-breaking and contact-forming events. Within this framework, the organization and dynamics of interfacial contacts provide a molecular basis for effective friction. Furthermore, Markov state model analysis of coarse-grained and all-atom trajectories identifies corresponding orientational macrostates while revealing pathway-dependent kinetic acceleration upon coarse graining. Together, these results establish a mechanistic connection between fibril polymorphism, interfacial contact organization, and heterogeneous surface transport, providing a physical framework for understanding how fibril architecture may regulate the surface-mediated kinetics underlying Aβ42 secondary nucleation.

## 1 INTRODUCTION

Protein misfolding and aggregation are defining features of several neurodegenerative diseases, particularly Alzheimer’s disease (AD) ^1,2^. The loss of protein structural stability and the subsequent formation of ordered aggregates are common molecular features of many neurodegenerative diseases. In particular, Alzheimer’s disease (AD) is characterized by the abnormal self-association of amyloid-β (Aβ) peptides into a heterogeneous population of soluble oligomers, protofibrils, and mature fibrils^3^. Although fibrillar deposits are a pathological hallmark of AD, accumulating evidence suggests that soluble oligomeric assemblies are the principal mediators of neuronal toxicity, impairing synaptic function and promoting cognitive decline^4^. The conversion of soluble Aβ monomers into higher-order aggregates occurs through a multistep nucleation-dependent process that includes nucleus formation, fibril growth, fragmentation, and fibril-catalyzed secondary nucleation ^5,6^.

The monomers spontaneously assemble into stable nuclei, a process hindered by a substantial free-energy barrier ^7^. Nuclei formation enhances the fibrils rapidly growing through monomer addition at their ends. However, amyloid formation is not governed solely by nucleation and elongation; secondary processes, including fibril fragmentation and surface-mediated secondary nucleation, substantially accelerate aggregate propagation^8,9^. Structural studies of Aβ oligomers have revealed a diverse range of intermediate assemblies^10^, highlighting the complexity of the aggregation pathway. In particular, pre-existing fibrils act as catalytic templates that adsorb soluble monomers, promote their lateral diffusion and conformational rearrangement, and stabilize aggregation-prone intermediates^11^. These surface interactions reduce the energetic barrier for nucleation, leading to the continuous generation of new nuclei and toxic oligomeric species. Consequently, secondary nucleation has emerged as a dominant amplification mechanism under physiological conditions, driving the rapid spread of amyloid aggregates through an autocatalytic process and contributing significantly to the progression of Alzheimer’s disease^12^. Experimental techniques, including kinetic assays, atomic force microscopy, cryogenic electron microscopy, and single-molecule fluorescence measurements, have demonstrated that fibril surfaces facilitate the formation of new nuclei independently helps of fibril nuclentation^13,14^. However, the transient and structurally heterogeneous nature of these intermediates makes their atomic-level characterization challenging. Current evidence suggests that secondary nucleation is controlled by a fine balance between monomer–surface interactions and molecular mobility, with efficient nucleus formation occurring only within a narrow range of interaction strengths^15–17^.

Computational modelling has become an indispensable tool for investigating the molecular mechanisms of amyloid aggregation^18^. The atomistic molecular dynamics simulations provide detailed structural information about the fibril surface and monomer mediated surface, whereas, their applicability is often restricted by the long timescales associated with nucleation and fibril growth^19,20^. In contrast, coarse-grained simulation approaches extend the accessible temporal and spatial scales, enabling the exploration of multiple aggregation pathways and revealing how peptide–surface interactions, molecular flexibility, and surface properties regulate aggregate formation^21–23^. Recent studies highlighted the computational methodologies, demonstrating how advances in simulation techniques have significantly improved our understanding of the complex and multiscale nature of amyloid assembly^24^. Enhanced sampling methods overcome free-energy barriers and expand conformational sampling beyond conventional simulations. These approaches reveal metastable states and transition pathways through multidimensional free-energy landscapes, providing mechanistic insights into complex aggregation processes ^25,26^.

Surface-mediated aggregation has emerged as a key mechanism in amyloid propagation, where the adsorption and lateral diffusion of protein monomers on fibril surfaces strongly influence nucleation efficiency ^5,27^. Despite these advances, the microscopic relationship between monomer conformational changes, surface diffusion, and nucleation remains incompletely understood. In particular, how distinct conformational states regulate monomer mobility and determine the transition to aggregation-competent structures on fibril surfaces remains an open question. The diffusion of adsorbed protein monomers represents a fundamental process linking molecular biophysics with broader principles of nonequilibrium statistical mechanics. The diffusion governs the stochastic motion of molecules and is strongly influenced by their surrounding environment. In biological systems, protein mobility varies considerably depending on molecular crowding and intermolecular interactions. Proteins diffuse much more slowly within the highly crowded intracellular environment than in dilute aqueous solution ^28,29^. Amyloid fibril surfaces actively regulate monomer dynamics by promoting adsorption, lateral diffusion, and conformational rearrangements that precede nucleation. Structural heterogeneity, including surface defects and specific interactions such as hydrophobic and electrostatic contribute differently to different Aβ-SAM systems and to different aggregation stages, and enhances the secondary nucleation and other aggregation processes, thereby contributing to the formation of cytotoxic amyloid species^30,31^.

To investigate these surface-driven processes, we employ the openAWSEM simulation framework^32^, which has demonstrated strong performance in capturing physicochemical interactions, self-assembly behavior, and amyloid fibril formation across multiple studies^33^. Based on its ability to efficiently access biologically relevant timescales with molecular details, openAWSEM is particularly well-suited for mesoscale analysis of peptide diffusion and aggregation dynamics on fibril surfaces^27,34^. It helps to understand the detailed mechanistic exploration of surface-mediated amyloid nucleation processes. This study elucidates the molecular mechanisms by which fibril surface interactions govern amyloid aggregation. Specifically, we have investigated how surface-mediated adsorption, monomer diffusion, secondary nucleation, and fibril elongation collectively influence aggregation pathways and shape the free-energy landscape underlying amyloid propagation^34^. To ensure physical robustness and structural fidelity of polymorphism amyloids, insights obtained from openAWSEM coarse-grained simulations are systematically validated against complementary all-atom (AA) molecular dynamics simulations, enabling cross-scale consistency in the observed mechanisms. Ultimately, this integrated approach provides a mechanistic understanding of amyloid assembly while offering a bridge between mesoscale dynamics and atomistic resolution, with potential implications for future experimental and therapeutic strategies targeting amyloid-associated disorders.

## 2 METHODS

### 2.1 Modeling Polymorphic Fibrils: An OpenAWSEM-Based Preparation and Simulation Protocol

In this study, the OpenAWSEM (Associative memory, Water-mediated Structure, and Energy Model) has been used as the molecular simulation platform^35^. Implemented within OpenMM, OpenAWSEM is a coarse-grained protein modeling framework that provides high flexibility and efficient GPU acceleration^32,35^. In comparison to the original AWSEM framework, OpenAWSEM preserves the key interactions governing protein energy landscapes and allows simulations of larger systems on extended timescales. OpenAWSEM represents each amino acid with a three-bead model consisting of C_α_, O, and C_β_ atoms. The C_α_ and O beads describe the backbone geometry, while the C_β_ bead captures side-chain orientation and interactions^36,37^. Glycine is the only exception and is modeled with C_α_ and O beads. This coarse-grained representation reduces the number of degrees of freedom and allows the use of larger integration timesteps; consequently, with established OpenAWSEM methodologies^38,39^, a 5 fs timestep was employed in all simulations. To assess how fibril surface architecture influences monomer diffusion, we constructed computational models in which the monomer conformation in the fibril was restrained using the single-fragment memory structure bias^36^ while different Aβ42 fibril polymorphs were generated. This design enabled a direct comparison of monomer–fibril interactions and diffusion behavior across the different fibrillar assemblies. Fibril surface architectures were constructed based on experimentally resolved two structures: the U-shaped fibril (PDB ID: 2LMN^40^) and the S-shaped fibril (PDB ID: 2MXU^41^). Continuous fibril surfaces were constructed by replicating and extending chain segments along the fibril principal axis. The U-shaped fibril formed a surface with two-layer symmetry, whereas the S-shaped fibril exhibited a single-layer extended arrangement. The extension of fibril structures was carried out using the CreateFibril 2.5 tool^42^ (**Figure S1**). For this study, the simulation setup followed a similar methodology, which was described in our previous work.^27^ The initial position and orientation of the monomer were not constrained, allowing it to freely diffuse and interact with the fibril surface without any imposed bias. The simulations were conducted in two stages: (i) the monomer approaching the fibril surface from a free state, and (ii) the monomer diffusing along the fibril surface after adsorption. Following the protocol established^43^, the initial monomer position was selected according to the distance-dependent binding free-energy profile between the monomer and the fibril surface. Previous simulations demonstrated that the binding free energy decreases markedly when the monomer approaches within around 3 nm of the fibril surface, suggesting the presence of favorable long-range attractive interactions. Accordingly, monomers were initially positioned above the fibril surface within this interaction range but without direct surface contact, as shown in **Figure 1**. The initial center-of-mass separations between the monomer and fibril surface were 24.2 Å and 22.7 Å for the S-shape and U-shape fibrils, respectively, reflecting differences in fibril geometry while ensuring comparable starting conditions for subsequent adsorption and diffusion analyses.

**Figure 1.**
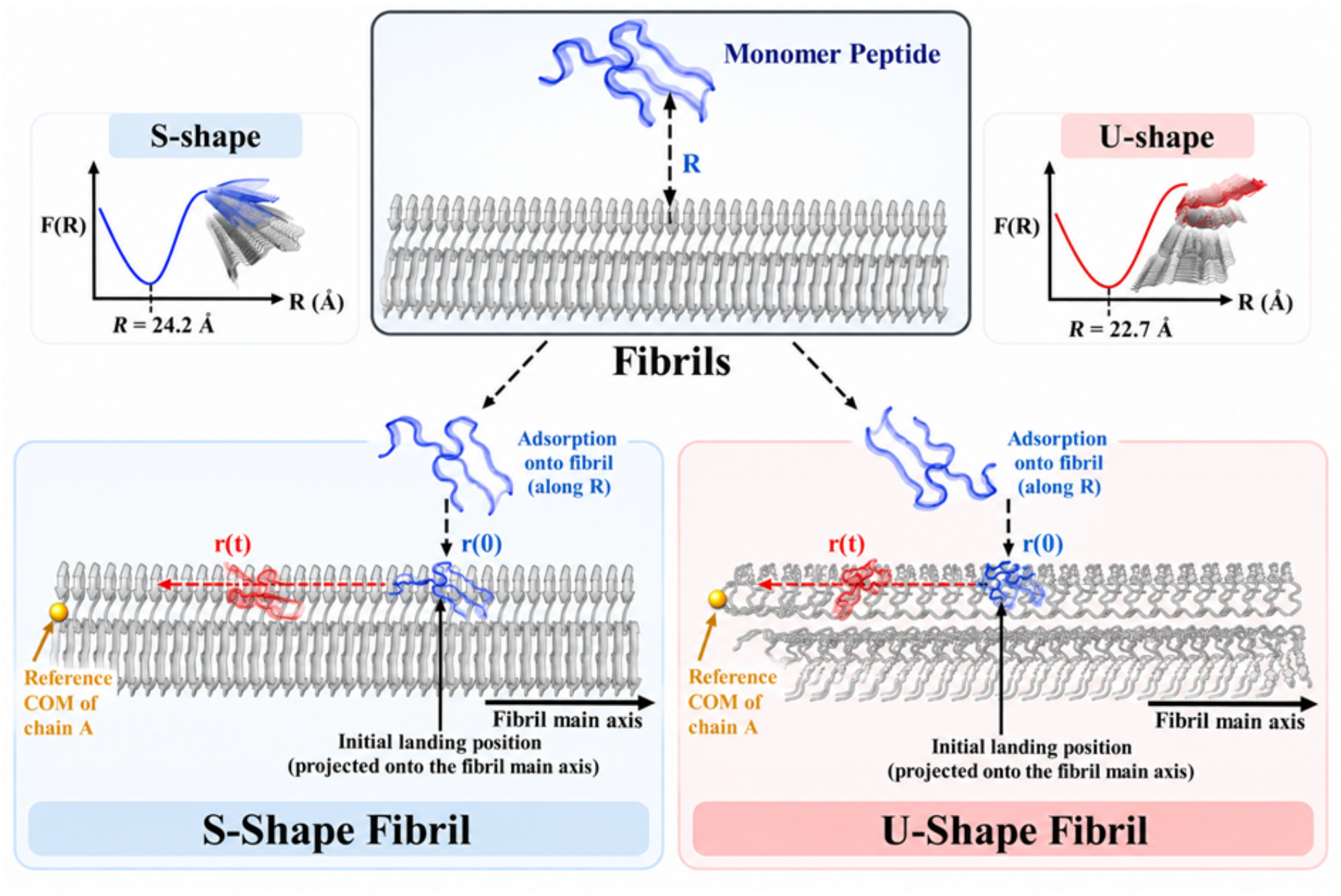
Schematic representation of Aβ monomer adsorption and diffusion on polymorphic fibril surfaces.

The surface-transport process is divided into two stages: (i) monomer adsorption onto the fibril surface (top) and (ii) lateral diffusion along the fibril main axis (bottom). In the adsorption stage, a free Aβ monomer (blue) approaches the fibril surface along the monomer–fibril separation coordinate, *R*. The corresponding free-energy profiles, *F*(*R*), identify the preferred monomer–fibril separation at approximately 24.2 Å for the S-shaped fibril and 22.7 Å for the U-shaped fibril. After adsorption, the center of mass (COM) of the monomer is projected onto the fibril main axis to define its initial landing position, *r*(0). The subsequent displacement of the monomer along the fibril surface is denoted by *r*(*t*), measured relative to the COM of chain A at the end of the fibril (yellow circle), which serves as a fixed reference point. The fibrils are shown in gray, whereas the blue and red monomer structures indicate the initial and later positions, respectively. The dashed lines illustrate the relevant adsorption and diffusion coordinates. This definition provides a common geometrical framework for quantitatively comparing monomer adsorption and surface diffusion on the S-shaped and U-shaped Aβ42 fibril polymorphs.

Each simulation was performed for 50,000,000 integration steps, with coordinates saved every 1,000 steps. All subsequent structural and dynamical analyses were conducted using a 1,000-step stride to maintain consistency with the trajectory output frequency. Using a 5 fs timestep in OpenAWSEM, the total simulation time corresponds to an effective sampling duration of approximately 0.5 μs per trajectory. This framework enables a rigorous, side-by-side comparison of how distinct fibril surface architectures govern monomer adsorption and surface diffusion behaviors. When a monomer interacts with a fibrillar surface, it can either adsorb to the side surface and form a new nucleation-competent site or bind to the fibril to promote elongation. Hence, our study provides a novel and mechanistic insight into secondary nucleation dynamics relationships on the fibril surface.

### 2.2 Molecular Vector Matrix Method for Computing Orientational Order Parameters

The orientational behavior of monomers on the fibril surface is quantitatively characterized by the nematic order parameter P_2_. This parameter has been extensively used to quantify molecular alignment in liquid crystal systems and was more recently applied to amyloid assemblies^27,43–45^, where the molecular axis was generally defined using selected residues. However, residue-based definitions may be sensitive to local conformational fluctuations and may not reliably represent the overall molecular orientation. To address this limitation, we define the molecular axis based on the monomer’s global structure. Specifically, the molecular axis of each monomer is obtained by performing eigenvalue decomposition of the covariance matrix constructed from the coordinates of all C_α_ atoms of each molecule. The simulated trajectory gave one snapshot of molecular orientation per frame, from which a molecular vector matrix (covariance matrix) has been carried out. For a monomer containing *M* C_α_ atoms, the position vector of the *k*-th atom is denoted as *r_k_*. The mean position (center of mass) of the monomer is first computed as;

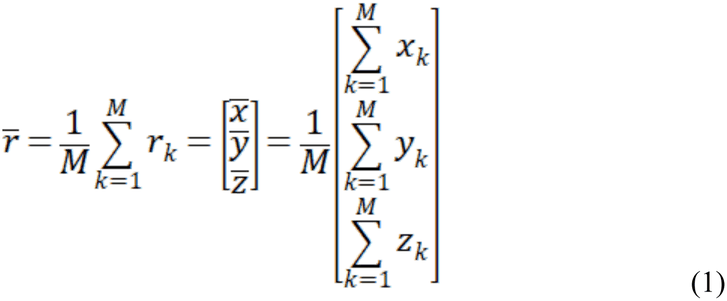

All coordinates are then centered by subtracting the mean position 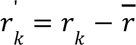. The covariance matrix is subsequently constructed as

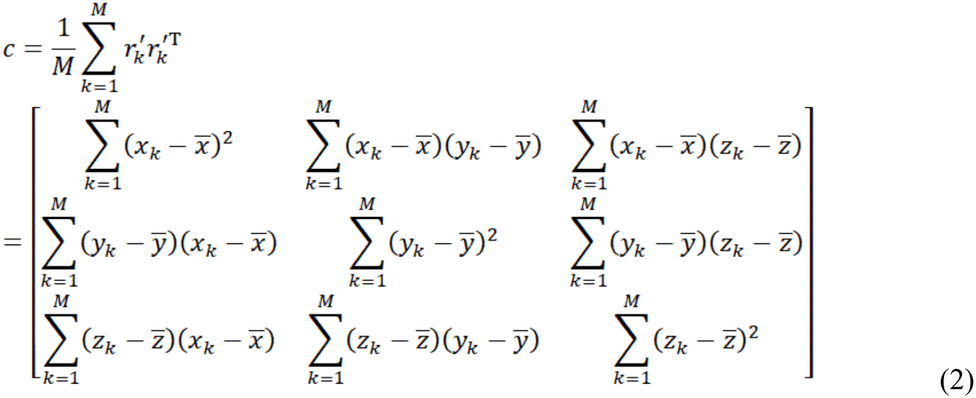

Eigenvalue decomposition of the covariance matrix is then performed:

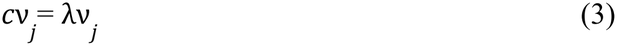

where λ and ν*_j_* denote the eigenvalues and corresponding eigenvectors, respectively. The eigenvector associated with the largest eigenvalue is selected as the molecular vector of the monomer, representing the direction of maximal structural extension. This procedure captures the global conformational anisotropy of the monomer and provides a more robust and physically meaningful definition of the molecular vector (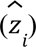). Based on this molecular vector, the nematic order parameter is given by

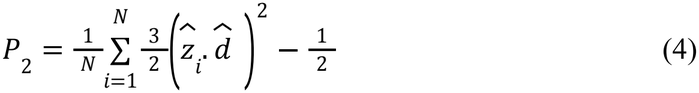

where *d̂* denotes the principal axis of the fibril (or the fibril main axis), defined using the *C_α_* atoms of residues 24 and 25 from chains 1 to 31 and normalized to a unit vector, and 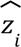 represents the molecular vector of the *i^th^* monomer, and *N* refers to the number of monomers considered in the calculation (N=1 in our case). The nematic order parameter P_2_, as defined in Eq.(4), takes values in the range −0.5 to 1, where P_2_≈1 indicates the parallel orientation of monomer on the fibril, P_2_≈−0.5 corresponds to perpendicular orientation, and P_2_≈0 represents intermediate orientations.

### 2.3 Mean Squared Displacement (MSD)

In statistical mechanics, the mean squared displacement (MSD) is widely used to describe a particle’s positional deviation from its initial position over time. It is a fundamental measure of diffusive behavior^46^. In this study, MSD analysis was employed to characterize the one-dimensional diffusion of monomers on fibril surfaces, defined as

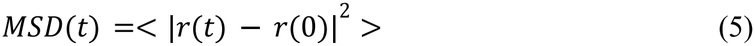

where *r*(0) and *r*(*t*) denote the monomer positions at the initial time and at time *t*, respectively. Here, the position vector r was defined as the projected distance along the fibril principal axis between the center of mass (COM) of the monomer and the COM of reference chain A within the fibril. Chain A, located at one end of the fibril, was used as a reference to define the relative displacement direction along the fibril surface **(Figure1)**. For a one-dimensional diffusion process, the diffusion coefficient *D* can be obtained using the Einstein relation^47^:

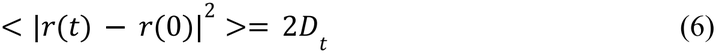

In the conventional trajectory-based analysis, the diffusion coefficient is calculated using the entire simulation trajectory under the assumption that the monomer maintains a relatively stable orientation throughout the simulation. However, during surface diffusion, monomers may undergo orientational transitions that alter their local diffusion behavior. As a result, analysis based solely on the complete trajectory may fail to capture diffusion characteristics associated with distinct orientational states accurately. To address this limitation, a segment-based analysis was further implemented in this study. Individual trajectories were partitioned into multiple time segments according to changes in monomer orientation relative to the fibril principal axis. Within each segment, a local diffusion coefficient *D_n_* was independently calculated. The overall diffusion coefficient was then obtained using a time-weighted average:

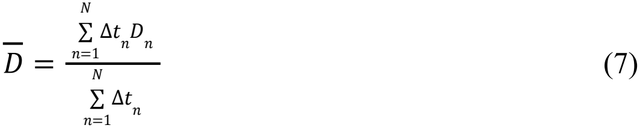

Where *D̄* represents the averaged diffusion coefficient, *D_n_* is the local diffusion coefficient corresponding to the *n*-th segment, and Δ*t_n_* denotes the duration of the corresponding segment.

This approach enables a more accurate characterization of monomer diffusion by explicitly accounting for orientational transitions occurring during surface diffusion and provides improved insight into the coupling between monomer orientation and fibril surface dynamics.

### 2.4 Surface Roughness (*S*_R_)

To characterize the dynamic geometry of amyloid fibril surfaces, a principal component analysis (PCA)-based surface representation was developed. Unlike conventional best-fit plane approaches derived from a single static structure^33^, this method incorporates conformational fluctuations sampled throughout molecular dynamics (MD) trajectories, thereby capturing the intrinsic dynamic characteristics of fibril surfaces^48,49^. The fibril U-shaped morphologies were analyzed and the surface regions were defined: the N-terminal surface (residues 1–16) and the C-terminal surface (residues 26–32). In each case, Cα atoms within the corresponding residue ranges from all peptide chains were selected to represent the surface. Before analysis, all trajectory frames were aligned to a reference structure using least-squares fitting to remove global translational and rotational motions. For a system containing N selected atoms, the coordinates of frame f were represented as a 3N-dimensional vector:

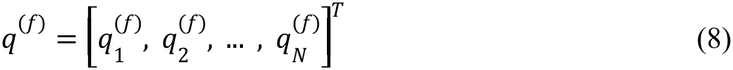

where 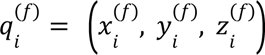 denotes the Cartesian coordinates of atom *i* at frame *f*.

The coordinate matrix *X*, constructed from all frames, was used to compute the covariance matrix:

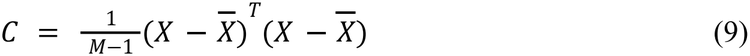

where *X̄* is the mean structure, and M is the total number of frames. Eigenvalue decomposition of C yields:

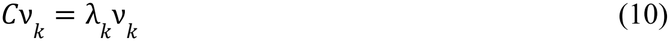

where ν*_k_* and ν*_k_* are the *k*-th eigenvector and eigenvalue, respectively. Each eigenvector was reshaped into an *N*×3 matrix describing collective atomic displacement patterns. To construct a dynamic surface plane, adjacent principal component pairs (PC*_i_*, PC*_i+1_*) were analyzed. For each component, the average displacement vector over all atoms was computed:

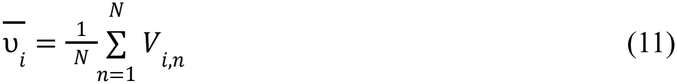

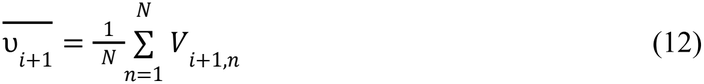

where *V_i,n_* represents the displacement vector of atom *n* in principal component *i*. The normal vector of the PCA-derived surface plane was defined as:

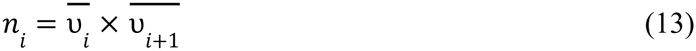

and normalized as:

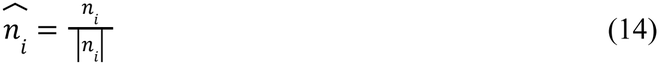

The time-averaged centroid of the selected surface atoms was used as a reference point (*x*_0_, *y*_0_, *z*_0_), allowing the plane equation to be expressed as:

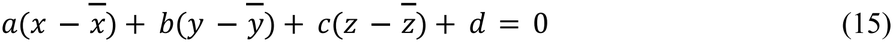

where 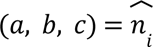. To evaluate how well each PCA-derived plane represents the fibril surface, the perpendicular distance between each atom j and the plane was computed:

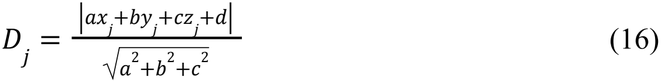

where *D_j_* is the shortest distance from atom *j* to the plane. The surface roughness (S_R_) was then defined as the root-mean-square deviation of atomic distances from the plane:

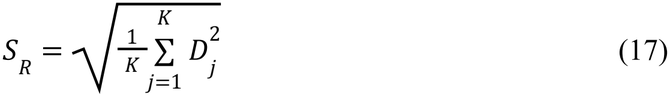

where *K* is the total number of selected atomic coordinates for each fibril system, and for each surface (N-terminal and C-terminal), multiple adjacent principal component pairs were systematically evaluated. The PCA pair yielding the minimum *S_R_* value was selected as the optimal dynamic surface representation **Figure S2** for both the simulated trajectories. The schematic eigenvector representation of the monomer on the fibril surface is based on the molecular vector of fibril is represented in **Figure S3.** This clearly shows that the monomer is found with different orientations on the fibril surface. This approach identifies collective motions that best describe the fibril surface topology while explicitly accounting for structural fluctuations sampled during MD simulations.

### 2.5 Root-mean-square deviation (RMSD)

To investigate how the fibril surface changes the monomer conformations, we quantified structural changes observed during coarse-grained simulation using the root-mean-square deviation (RMSD)^50,51^. RMSD provides a measure of the average positional deviation of atomic coordinates from a reference structure and is commonly used to assess structural stability and conformational changes over time. Before RMSD calculation, all trajectory frames were aligned to the reference structure to remove overall translational and rotational motions. RMSD was calculated with respect to the reference structure and is defined as:

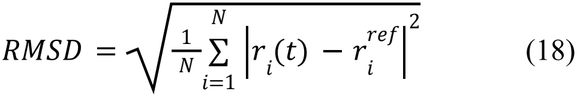

where *N* is the number of selected atoms, *r_i_* is the position of the atom *i* at time *t*, and 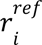 is the position of the same atom in the reference structure.

## 3. RESULTS

### 3.1 Orientation-dependent behavior of monomers on polymorphic fibril surfaces

To investigate how fibril polymorphism influences the orientational dynamics of adsorbed Aβ42 monomers, the monomers were initially placed above the S-shaped and U-shaped fibril surfaces at their preferred monomer–fibril separations (24.2 and 22.7 Å, respectively; **Figure 1** and Methods 2.1). After adsorption, the monomers remained associated with the fibril surface and underwent predominantly lateral motion along the fibril axis. We therefore examined whether this surface transport was accompanied by preferential monomer orientations and transitions between different orientational configurations. As illustrated schematically in **Figure 2A**, three representative orientational configurations can be distinguished according to the alignment of the monomer relative to the fibril main axis: parallel, perpendicular, and intermediate. These orientations were quantified using the nematic order parameter (P_2_) (See Methods), for which (P_2_) approaches 1 when the monomer and fibril axes are parallel and −0.5 when they are perpendicular. Configurations with intermediate alignment exhibit (P_2_) values between these limiting cases, typically within approximately 0–0.4 in the present simulations.

**Figure 2.**
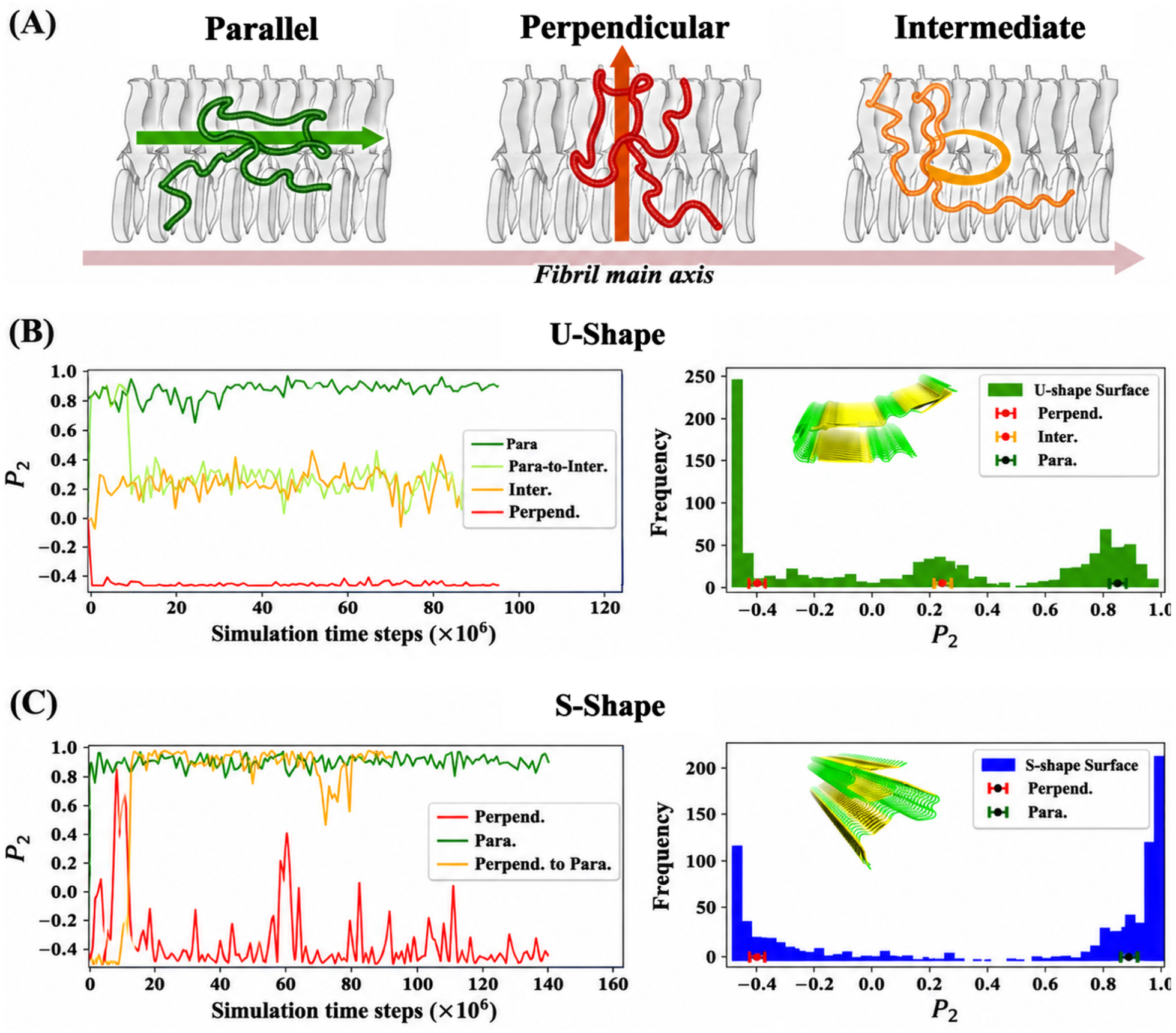
Orientational states and dynamics of Aβ42 monomers on U-shaped and S-shaped fibril surfaces. **(A)** Schematic representations of the three monomer orientations defined relative to the fibril main axis: parallel, perpendicular, and intermediate. The arrows indicate the principal monomer orientation relative to the fibril axis. **(B)** Orientational dynamics on the U-shaped fibril surface. The left panel shows representative time evolutions of the nematic order parameter (P_2_) for monomers adopting parallel, perpendicular, intermediate, or parallel-to-intermediate transition behavior. Parallel configurations exhibit (P_2_) values close to 1, perpendicular configurations approach −0.5, and intermediate configurations typically populate (P_2_ approximately 0–0.4). The right panel shows the corresponding overall frequency distribution of (P_2_), together with representative (P_2_) values for the parallel, intermediate, and perpendicular orientation classes. **(C)** Orientational dynamics on the S-shaped fibril surface. Representative trajectories in the left panel show predominantly parallel and perpendicular configurations, together with a trajectory undergoing a perpendicular-to-parallel orientational transition. The corresponding (P_2_) frequency distribution in the right panel is strongly populated near the parallel and perpendicular limits, whereas intermediate (P_2_) values are less populated and occur mainly during orientational transitions. These results demonstrate that the U-shaped fibril accommodates a broader range of intermediate orientations, whereas the S-shaped fibril more strongly constrains the monomer to the two limiting parallel and perpendicular configurations.

The U-shaped fibril exhibits substantial orientational diversity (**Figure 2B**). Representative trajectories show monomers that remain predominantly parallel (P_2_ approximately 0.8 - 1.0)) or perpendicular (P_2_ approximately −0.5), together with trajectories that populate intermediate orientations or undergo transitions from the parallel state toward intermediate (P_2_) values. The corresponding (P_2_) histogram spans a broad range from approximately −0.5 to 1.0, with pronounced populations near the parallel and perpendicular limits and an additional population within the intermediate region around (P_2_ approximately 0.2 - 0.3). These results indicate that the U-shaped surface supports not only the two limiting orientations but also a substantial set of intermediate configurations that can participate in orientational reorganization.

A different orientational behavior is observed on the S-shaped fibril surface (**Figure 2C**). The trajectories are dominated by two well-defined configurations: a parallel state with (P_2_ approximately 0.9–1.0) and a perpendicular state near (P_2_ approximately −0.4 to −0.5), consistent with our previous observations.^52^ Intermediate (P_2_) values are also sampled, but they occur primarily during transitions between the two limiting orientations rather than forming a comparably populated orientational class. This behavior is reflected in the (P_2_) histogram, which is strongly concentrated near the parallel and perpendicular regions, with relatively little population at intermediate values.

Taken together, these results demonstrate that monomer orientation is a dynamic property that depends strongly on fibril polymorphism. The S-shaped fibril constrains the adsorbed monomer predominantly to parallel and perpendicular configurations connected by relatively direct orientational transitions, whereas the U-shaped fibril permits a broader range of intermediate orientations. Thus, fibril surface topology does not merely determine which orientations are accessible; it also modulates the orientational pathways through which an adsorbed monomer reorganizes during surface transport.

### 3.2 Surface-dependent diffusion dynamics of monomers

We next examined how monomer orientation is related to lateral diffusion on the C-terminal surfaces of the U-shaped and S-shaped fibrils. **Figure 3** summarizes the diffusion coefficients as a function of the average orientation angle of the adsorbed monomer. Because orientations parallel to the fibril axis can correspond to angles approaching either 0° or 180°, the orientation angle is interpreted together with the structural classification introduced in **Figure 2**. On the U-shaped fibril surface (**Figure 3A**), monomer diffusion exhibits pronounced heterogeneity across different orientational classes. Parallel configurations can be separated into three dynamical regimes, denoted Para.*fast*, Para.*middle*, and Para.*slow*. Although all three correspond to predominantly parallel alignment with the fibril axis, their diffusion coefficients differ substantially. This observation demonstrates that orientation alone is insufficient to determine monomer mobility and suggests that local peptide–fibril interactions and surface environments provide an additional level of dynamical regulation.

**Figure 3.**
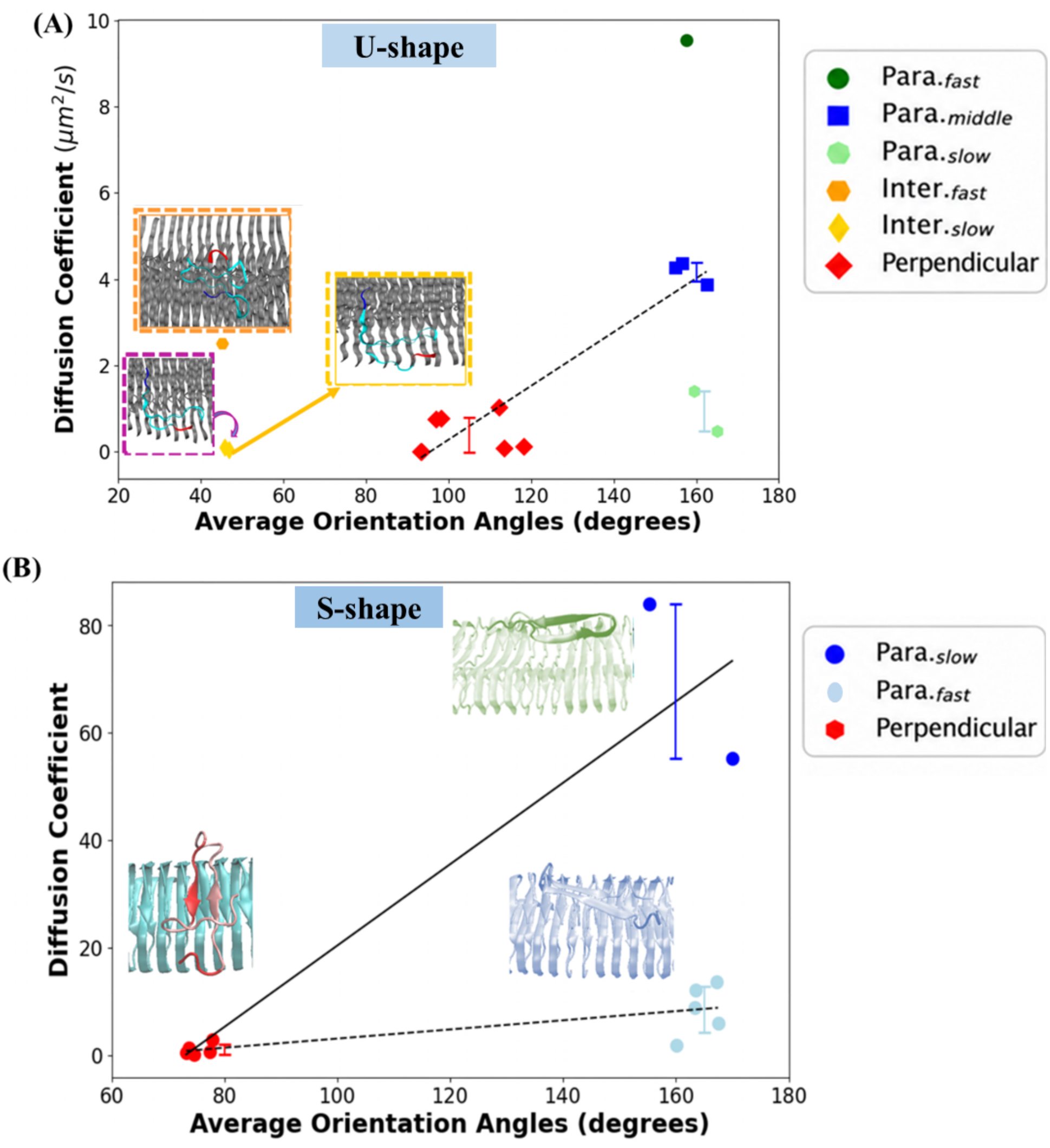
Orientation-dependent surface diffusion of Aβ42 monomers on U-shaped and S-shaped fibril polymorphs. (A) Diffusion coefficients of monomers on the U-shaped fibril surface plotted against the average monomer orientation angle relative to the fibril main axis. Parallel configurations (at ∼160°) are separated into fast (solid-green circles), intermediate (solid-blue squares), and slow (solid-lightgreen hexagons) dynamical subgroups (Para.fast, Para.middle, and Para.slow), whereas intermediate configurations are divided into Intermediate.fast (solid-orange hexagons) and Intermediate.slow (solid-yellow diamonds) states. Perpendicular configurations (solid-red diamonds) exhibit comparatively low diffusion coefficients. Representative structures illustrate that monomers with similar average orientation angles can nevertheless adopt different conformations and exhibit markedly different mobilities. (B) Corresponding relationship for the S-shaped fibril surface, showing fast and slow parallel populations together with perpendicular configurations (Data reproduced with permission^27^). Parallel configurations (solid-green squares and solid-blue circles) generally exhibit greater surface mobility than perpendicular configurations (solid-red diamonds), although substantial variation remains within the parallel class. Solid and dashed lines are guides to the eye highlighting the distinct diffusion regimes. Insets show representative monomers–fibril configurations associated with selected dynamical states. Together, the two panels demonstrate that monomer orientation provides an important geometrical constraint on surface diffusion, whereas local conformation and fibril-surface environment further modulate the diffusion rate within a given orientational class.

The intermediate configurations show an even more striking example of this heterogeneity. Two distinct diffusion regimes are observed at similar intermediate orientation angles. The Intermediate.*fast* state exhibits a diffusion coefficient of approximately 2.5 μm^2^/s, whereas the Intermediate.*slow* state has a diffusion coefficient close to zero. Structural inspection indicates that the Intermediate.*fast* monomer adopts a more extended configuration oriented obliquely relative to the fibril axis, whereas the Intermediate.*slow* configuration adopts a more bent, L-shaped geometry containing both longitudinal and transverse segments. Thus, similar average orientation angles can correspond to markedly different mobilities when the internal conformation and pattern of surface contacts differ.

Perpendicular configurations on the U-shaped surface generally display low diffusion coefficients, consistent with stronger restriction of lateral motion when the monomer axis is oriented across the fibril direction. Taken together, the U-shaped system therefore contains multiple dynamical subpopulations within the same broad orientational classes. This behavior is consistent with the broader orientational ensemble identified in **Figure 2** and indicates that the U-shaped surface supports a heterogeneous interfacial energy landscape.

A related but simpler relationship is observed for the S-shaped fibril surface (**Figure 3B**).^27^ The monomers predominantly populate parallel and perpendicular configurations, consistent with the orientational distribution shown in **Figure 2C**. Parallel configurations exhibit substantially higher diffusion coefficients than perpendicular configurations, although a slower parallel subpopulation is also present. This again indicates that favorable alignment with the fibril axis promotes rapid surface transport but does not uniquely determine the diffusion rate.

Comparison of the two fibril polymorphs therefore reveals two levels of control over monomer motion. First, the relative orientation of the monomer with respect to the fibril axis provides a general geometrical constraint on diffusion, with parallel alignment favoring faster motion and perpendicular alignment restricting lateral displacement (**Table1**). Second, substantial variation in diffusion persists within a given orientational class, indicating that local surface structure, monomer conformation, and peptide–fibril contact patterns also contribute to the effective resistance experienced during motion. These observations suggest that fibril polymorphism regulates surface diffusion not simply by selecting monomer orientation, but by reshaping the local interfacial environment within which a given orientation moves (**Table2 and Table S2**). In the following sections, we therefore examine surface roughness and peptide–fibril contact dynamics to determine how these structural features contribute to the heterogeneous diffusion behavior observed here.

### 3.3 Polymorph-dependent surface roughness and its implications for monomer diffusion

The results presented in **Figure 3** indicate that monomers with similar orientations can exhibit substantially different diffusion coefficients, suggesting that monomer mobility is influenced not only by its alignment relative to the fibril axis but also by the local surface environment. To examine the structural origin of this heterogeneity, we quantified the geometrical surface roughness, (S_R_) (**Methods 2.4**), of the N-terminal and C-terminal surfaces of the S-shaped and U-shaped fibrils. As shown in **Figure 4**, both fibril polymorphs exhibit a pronounced difference in surface roughness between their N-terminal and C-terminal regions, with the former being considerably rougher than the latter. Moreover, the U-shaped fibril exhibits greater surface roughness than the S-shaped fibril in both regions. Among the four surfaces examined, the N-terminal surface of the U-shaped fibril exhibits the highest (S_R_), whereas the C-terminal surface of the S-shaped fibril exhibits the lowest. These results reveal two levels of structural heterogeneity arising from fibril polymorphism and the distinct molecular organization of individual fibril surfaces.

**Figure 4.**
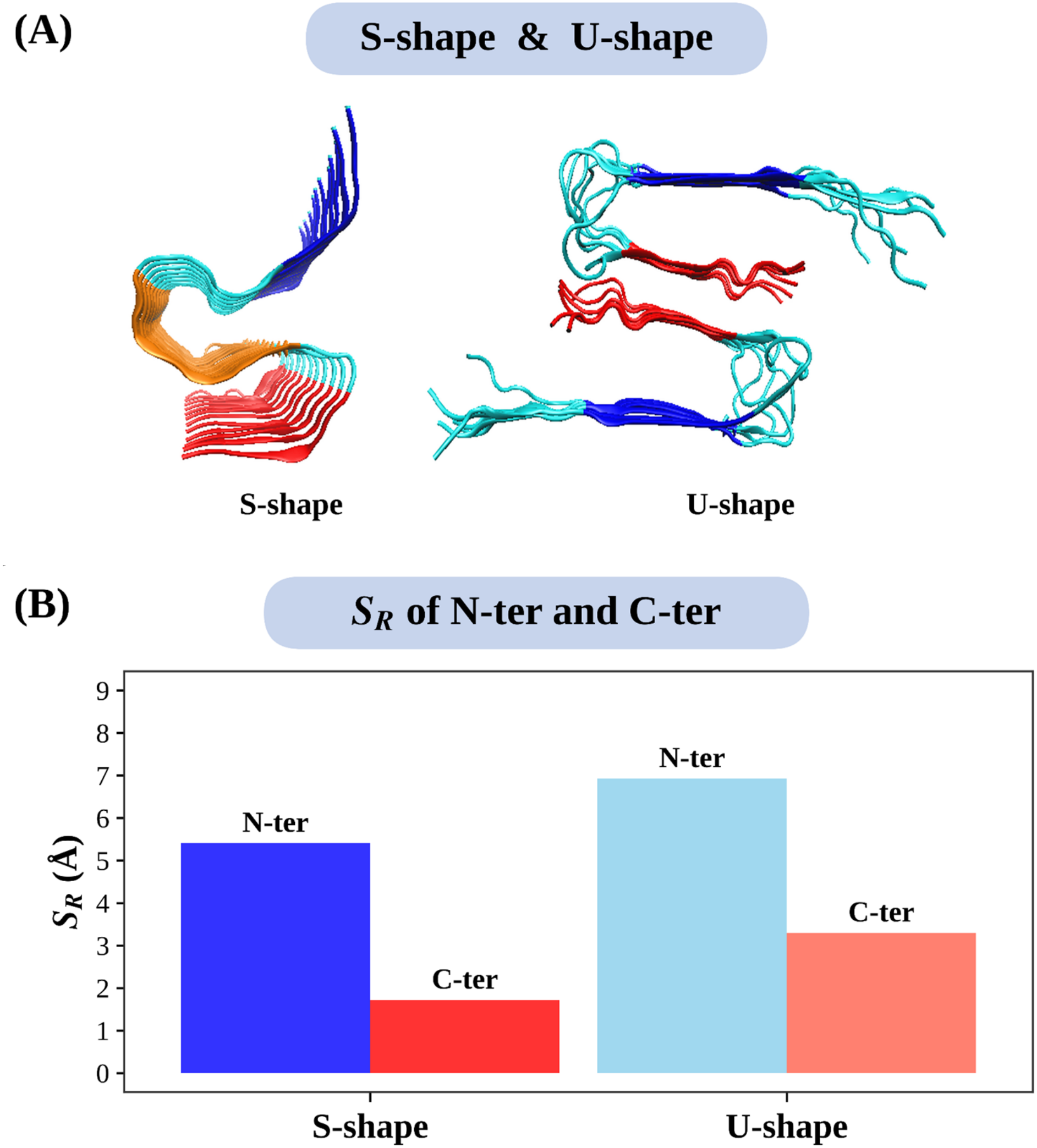
Orientation-independent monomer diffusion and its correlation with fibril surface roughness. **(A)** The schematic representation of the S-shape and U-shape fibril surface. **(B)** Quantification of surface roughness (S_R_) for the N-terminal and C-terminal regions of both S-shaped and U-shaped fibrils. The N-terminal regions consistently exhibit larger displacement values, indicating higher surface heterogeneity.

From an energy landscape perspective, geometrical variations along the fibril surface may introduce spatial heterogeneity in peptide–fibril interactions, giving rise to a corrugated interfacial free-energy landscape. An adsorbed monomer diffusing across such a surface may encounter local free-energy barriers associated with the reorganization of interfacial contacts. In contrast, a geometrically smoother surface may impose fewer structural constraints on monomer displacement, thereby facilitating surface transport. Consistent with this physical picture, monomers diffuse faster on the relatively smooth C-terminal surface of the S-shaped fibril than on its N-terminal surface, whereas the roughest N-terminal surface of the U-shaped fibril exhibits the slowest diffusion (**Figure S4**). As these comparisons were made at comparable monomer orientations, the observed differences suggest that intrinsic surface properties provide an additional mechanism for regulating monomer mobility.

Nevertheless, geometrical roughness alone does not explicitly account for the strength, spatial organization, or persistence of individual peptide–fibril contacts. Monomers with similar orientations may therefore experience different effective resistance to motion, depending on how these contacts reorganize during diffusion. To establish a molecular-level connection between surface geometry and monomer mobility, we next examine the interfacial contact patterns and their dynamics associated with different diffusion regimes.

### 3.4 Monomer–Fibril Contact Dynamics

The results presented in Sections 3.2 and 3.3 suggest that monomer mobility on the fibril surface cannot be fully explained by monomer orientation or geometrical surface roughness alone. To gain molecular-level insight into the origin of this dynamical heterogeneity, we examined residue–residue contact probability maps between the adsorbed monomer and the U-shaped fibril surface. As shown in **Figure 5**, different diffusion modes exhibit distinct spatial distributions and degrees of localization of interfacial contacts, even within the same orientational class. For the parallel configurations (**Figure 5(a)**–**Figure 5(c)**), the contact patterns vary considerably among the three diffusion regimes. The parallel.*fast* configuration (**Figure 5(a)**) exhibits predominantly low-probability contacts distributed across the fibril surface, indicating limited localization of residue-specific interactions during surface transport. In contrast, the parallel.*middle* configuration (**Figure 5(b)**) displays several localized regions of higher contact probability, involving both the central hydrophobic segment and the C-terminal region of the monomer. Similar contact regions are observed in the parallel.*slow* configuration (**Figure 5(c)**), although the spatial distribution of the residue-pair contacts differs. These observations suggest that, even when monomers adopt similar orientations relative to the fibril axis, differences in their interfacial contact organization are associated with distinct diffusion behaviors.

**Figure 5.**
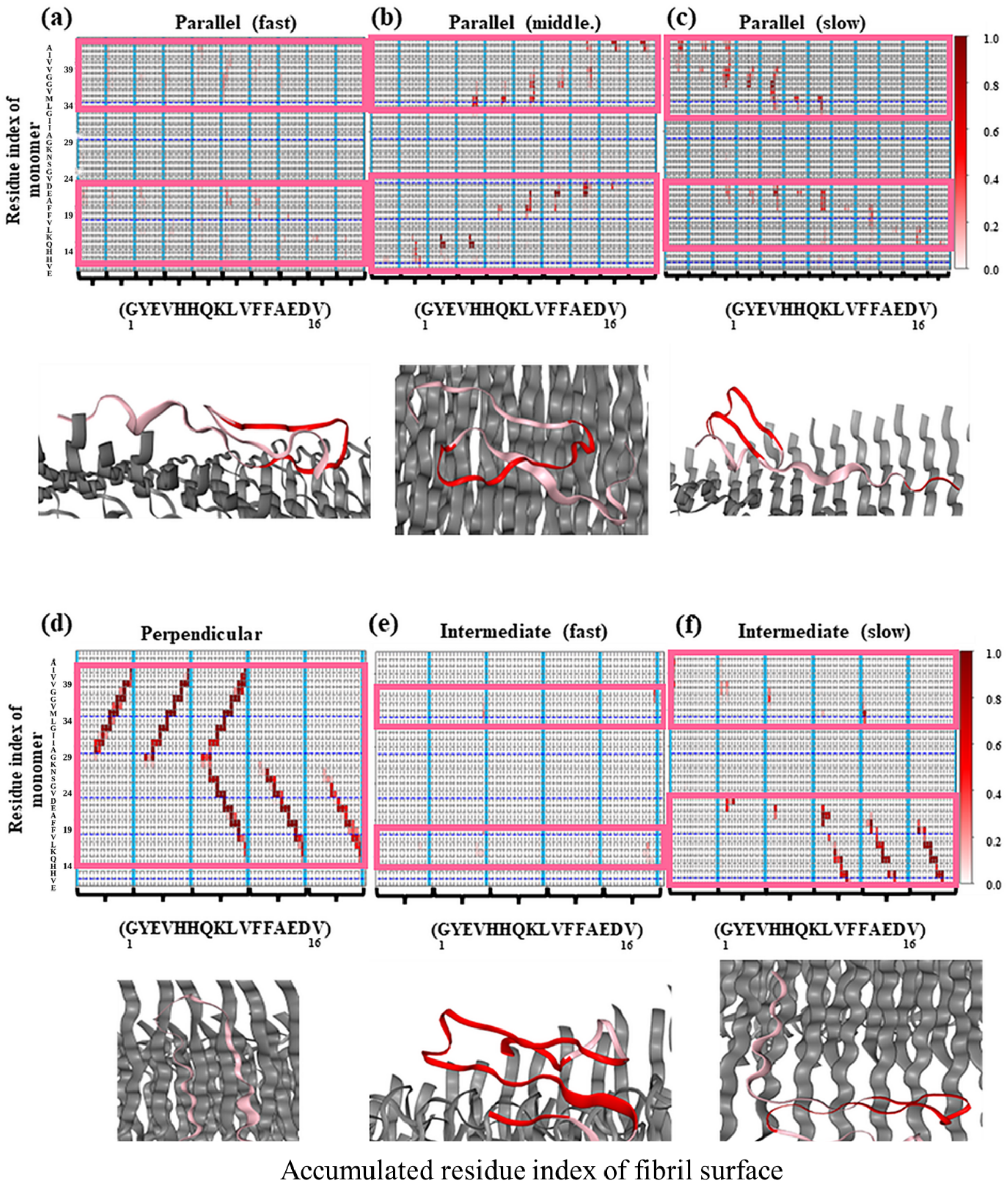
Residue-level probability contact maps are associated with Aβ42 (9-GYEVHHQKLVFFAEDV-24) monomer diffusion modes on the U-shaped fibril surface. Residue–residue probability contact maps and corresponding representative molecular configurations for (a–c) parallel monomers exhibiting fast, intermediate, and slow diffusion, respectively; (d) a perpendicular monomer; and (e, f) intermediate-orientation monomers exhibiting fast and slow diffusion, respectively. The horizontal axis represents the cumulative residue indices of the fibril surface, whereas the vertical axis corresponds to the residue indices of the adsorbed monomer. The color scale ranges from white (zero contact probability) to dark red (unit contact probability), indicating the fraction of the analyzed trajectory during which a given residue pair is in contact. Magenta boxes highlight monomer residue regions selected for comparison among the diffusion modes. Representative monomer–fibril configurations are shown below the corresponding contact maps, with the fibril represented in gray. The contact maps reveal distinct degrees of contact localization and spatial organization among the different diffusion modes, including those belonging to the same orientational class.

The perpendicular configuration exhibits a markedly different contact pattern (**Figure 5(d)**), characterized by well-defined diagonal bands of high contact probability involving consecutive monomer residues. The repetition of these bands across different fibril chains reflects the spatial organization of peptide–fibril contacts imposed by the periodic molecular architecture of the fibril. Compared with the parallel configurations, the perpendicular monomer exhibits a more extensive and organized pattern of high-probability contacts. Displacement along the fibril axis may therefore require substantial reorganization of these interfacial contacts, providing a possible molecular explanation for the restricted mobility observed in this orientation.

A similar contrast in contact organization is observed between the two intermediate-orientation configurations (**Figures 5(e)** and **Figure 5(f)**). The intermediate.*fast* configuration exhibits predominantly low-probability contacts, resembling the contact pattern observed for the parallel.*fast* configuration. In contrast, the intermediate.*slow* configuration displays localized bands of high contact probability, particularly involving the central hydrophobic LVFFA segment and adjacent residues (**Table 3**). The corresponding molecular structure reveals an L-shaped conformation containing both longitudinal and transverse segments relative to the fibril axis. This mixed geometry may impose additional constraints on the reorganization of interfacial contacts during surface displacement, consistent with its substantially lower diffusion coefficient despite having an average orientation angle similar to that of the intermediate.*fast* configuration.

**Table 1.**
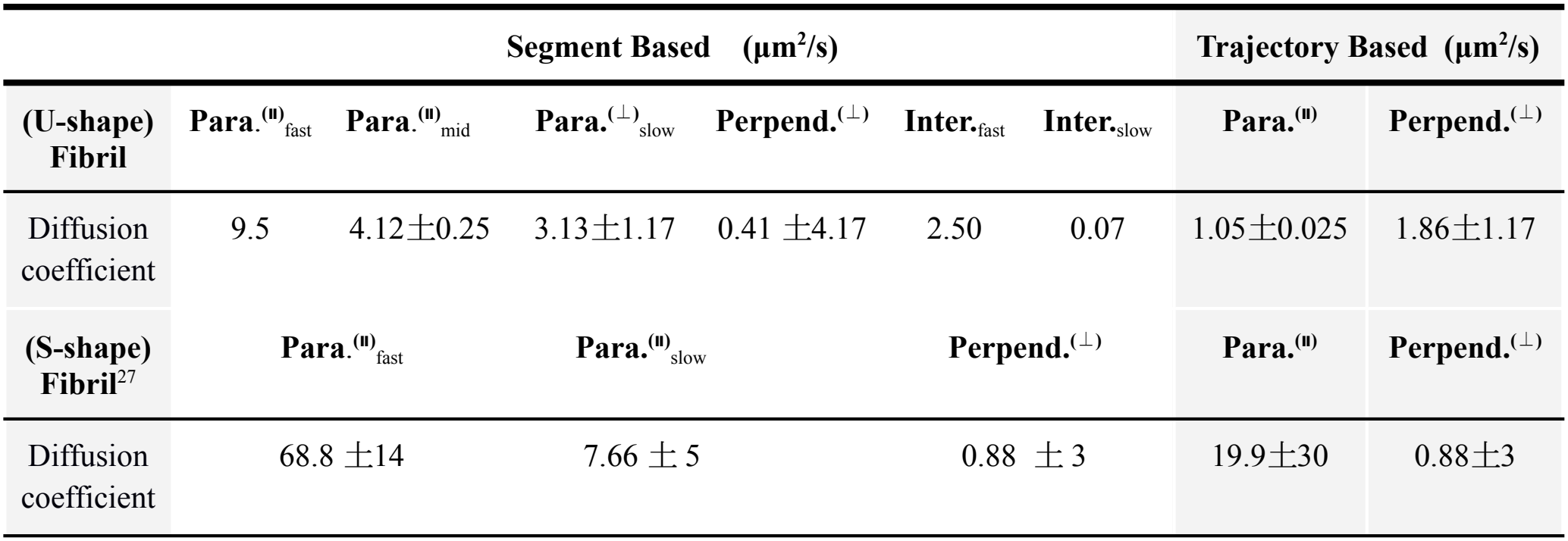
Diffusion coefficients calculated based on U-Shape.

| **Segment Based (μm<sup>2</sup>/s)** |  |  |  |  |  |  | **Trajectory Based (μm<sup>2</sup>/s)** |  |
| **(U-shape) Fibril** | **Para.<sup>(∥)</sup>**<sub>fast</sub> | **Para.<sup>(∥)</sup>**<sub>mid</sub> | **Para.<sup>(⊥)</sup>**<sub>slow</sub> | **Perpend.<sup>(⊥)</sup>** | **Inter.**<sub>fast</sub> | **Inter.**<sub>slow</sub> | **Para.<sup>(∥)</sup>** | **Perpend.<sup>(⊥)</sup>** |
|---|---|---|---|---|---|---|---|---|
| Diffusion coefficient | 9.5 | 4.12土0.25 | 3.13土1.17 | 0.41 土4.17 | 2.50 | 0.07 | 1.05土0.025 | 1.86土1.17 |
| **(S-shape) Fibril**<sup>27</sup> | **Para.<sup>(∥)</sup>**<sub>fast</sub> |  | **Para.<sup>(∥)</sup>**<sub>slow</sub> |  | **Perpend.<sup>(⊥)</sup>** |  | **Para.<sup>(∥)</sup>** | **Perpend.<sup>(⊥)</sup>** |
| Diffusion coefficient | 68.8 土14 |  | 7.66 土 5 |  | 0.88 土 3 |  | 19.9土30 | 0.88土3 |

**Table 2.** Details of Simulation Data Collection and Path modeling.

| **System / U-shape fibril** | **Mode** | **0** | **1** | **2** | **3** | **4** | **5** | **6** | **7** | **8** | **9** |
|---|---|---|---|---|---|---|---|---|---|---|---|
| Order parameter (P<sub>2</sub>) | **Para.** | 0-10<sup>a</sup> (frame) | 0-100 | - | - | - | - | 0-100 | 0-39<br>(46–79)<sup>b</sup> | - | 0-70 |
|  | **Inter.** | 11-100 | - | - | 0-16 | - | 0-100 | - | - | - | - |
|  | **Perp.** | - | - | 6-100 | 17-100 | 41-100 | - | - | 80-100 | 0-100 | 71-100 |
| Diffusion coefficient | **Para.** | 0-8 | 0-100 | - | - | - | - | 0-26 | 0-39<br>46-79 | - | 0-70 |
|  | **Inter.** | 11-100 | - | - | 0-16 | - | 33-88 | - | - | - | - |
|  | **Perp.** | - | - | 6-100 | 17-100 | 41-100 | - | - | 84-100 | 4-100 | 79-98 |

<sup>a</sup> represents the calculation performed on frame.
<sup>b</sup> Second, represents the second segment of trajectory exhibiting unusual P<sub>2</sub> values between frames.

**Table 3.**
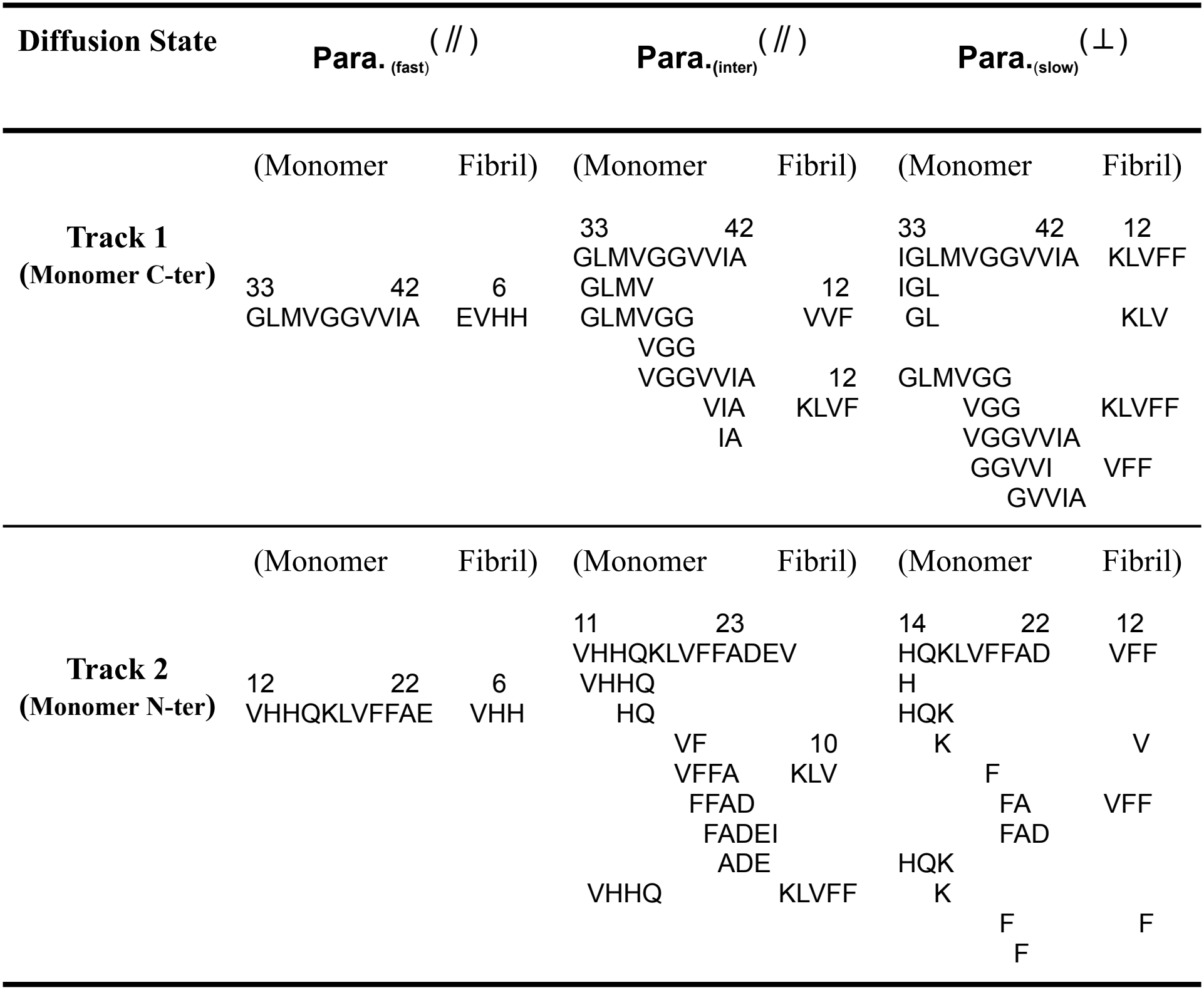
Contact maps between monomer and U-shape fibril C-terminal Surface residue.

| **Diffusion State** | **Para.** <sub>**(fast**)</sub><sup>(//)</sup> | **Para.**<sub>**(inter)**</sub><sup>(//)</sup> | **Para.**<sub>(**slow)**</sub><sup>(⊥)</sup> |
|---|---|---|---|
| **Track 1**<br>**(Monomer C-ter)** | (Monomer Fibril)<br>33 42 6<br>GLMVGGVVIA EVHH | (Monomer Fibril)<br>33 42<br>GLMVGGVVIA<br>GLMV 12<br>GLMVGG VVF<br>VGG<br>VGGVVIA 12<br>VIA KLVF<br>IA | (Monomer Fibril)<br>33 42 12<br>IGLMVGGVVIA KLVFF<br>IGL<br>GL KLV<br>GLMVGG<br>VGG KLVFF<br>VGGVVIA<br>GGVVI VFF<br>GVVIA |
| **Track 2**<br>**(Monomer N-ter)** | (Monomer Fibril)<br>12 22 6<br>VHHQKLVFFAE VHH | (Monomer Fibril)<br>11 23<br>VHHQKLVFFADEV<br>VHHQ<br>HQ<br>VF 10<br>VFFA KLV<br>FFAD<br>FADEI<br>ADE<br>VHHQ KLVFF | (Monomer Fibril)<br>14 22 12<br>HQKLVFFAD VFF<br>H<br>HQK<br>K V<br>F<br>FA VFF<br>FAD<br>HQK<br>K<br>F F<br>F |

Taken together, these results reveal a general association between residue-specific contact organization and monomer mobility. Rapid surface diffusion is characterized by relatively low localization of individual residue-pair contacts, whereas slower diffusion is accompanied by more localized and organized contact patterns. Importantly, low residue-pair contact probabilities do not necessarily imply weak adsorption, as a mobile monomer may remain associated with the fibril surface while continuously exchanging its contact partners. Thus, beyond monomer orientation and geometrical surface roughness, the manner in which interfacial contacts are reorganized during displacement may play an important role in determining the effective friction experienced by the monomer. These observations revealed a molecular description of surface diffusion in terms of dynamic contact breaking and formation, rather than monomer displacement across a structurally static interface.

From **Table 3**, it has been observed that the fast parallel diffusion state, where the monomer moves relatively fast along the fibril surface. For Track-1, the C-terminal monomer sequence GLMVGGVVIA makes a relatively limited contact with the fibril, involving residues around 42–47, including VHH. Similarly, Track-2 shows the N-terminal sequence VHHQKLVFFAE contacting a short fibril segment around residue 22, indicating relatively limited and transient interactions. In contrast, the intermediate parallel diffusion state showed the contact patterns become more extensive and diverse. In the Track-1 case, different portions of GLMVGGVVIA such as GLMV, GLMVGG, VGG, and VGGVVIA contact different regions of the fibril, including sequences such as KLVF and VVF. Whereas, Track-2 shows multiple contact configurations involving VHH, HQ, VF, VFFA, FFAD, FADEI, and other fragments. The slow state shows the most persistent contact network. For Track-1, the monomer C-terminal region IGLMVGGVVIA interacts with many fibril units, including KLV, KLVFF, and VFF. Track-2 also shows extensive contacts involving HQKLVFFAD and fibril sequences such as VFF and V. Thus, the slow-diffusion configurations are characterized by a more extensive contact network than the fast-diffusion configurations.

Overall, the probability contact maps demonstrate that diffusion kinetics significantly influence the stability and specificity of monomer–fibril interactions. Slow diffusion modes promote the formation of persistent and residue-specific contacts, whereas faster diffusion modes are characterized by transient, low-probability interactions with limited structural organization. Among the diffusion modes, the perpendicular orientation exhibited the most extensive and well-defined contact network, while the parallel-slow and intermediate-slow modes displayed sustained interactions indicative of stable monomer adsorption **Figure 3**. Hence, the coarse-grain simulation trajectories suggested that both diffusion dynamics and monomer orientation play critical roles in modulating molecular recognition, intermolecular contact formation, and the efficiency of amyloid fibril elongation.

### 3.5 MSM-Based Mapping of Conformational States and Kinetic Timescales between CG and AA Simulations

To establish a kinetic correspondence between the coarse-grained (CG) and all-atom (AA) simulations, we first examined whether the two models sample a common set of monomer–fibril conformational states. The OpenAWSEM (CG) and NAMD/CHARMM36 (AA) trajectories were analyzed independently using the same time-lagged independent component analysis (tICA) and Markov state model (MSM) workflow.^53,54^ The conformational space was discretized into microstates by k-means clustering, from which transition probability matrices and MSMs were constructed. Implied timescale analyses and macrostate populations are provided in **Figure S10**, with methodological details given in the Supporting Information (**Sec. 1.3**). For direct comparison between the two resolutions, the resulting conformational ensembles were projected onto two physically interpretable coordinates: the minimum monomer–fibril distance, *d*_min_, which characterizes interfacial contact, and the orientational order parameter, *P*_2_, which describes the orientation of the monomer relative to the fibril axis. This common representation allows structurally equivalent metastable states to be identified in the CG and AA trajectories before their transition kinetics are compared.

**Figure 6A** shows the free-energy landscape from the CG simulation. Three major basins, M0, M1 and M2, are resolved mainly along the P2 coordinate. M0 lies at low P2 (about −0.3) and corresponds predominantly to a perpendicular monomer orientation. M1 lies at intermediate P2 (about 0.4) and represents an intermediate orientation. M2 lies at high P2 (0.7–1.0) and corresponds to a predominantly parallel configuration. Representative structures confirm that these basins describe distinct orientations of the monomer on the fibril surface and not merely differences in monomer–fibril separation. **Figure 6B** shows the same three orientational classes obtained by AA simulation. The accessible d_min range and the relative basin populations differ from those in CG, but M0, M1 and M2 remain identifiable at low, intermediate and high P2, respectively. The representative atomistic structures show that the overall monomer orientations of these states are preserved. Three metastable orientations indicate that the AA model retains the principal peptide–fibril association modes and orientational degrees of freedom seen at CG-model.

**Figure 6.**
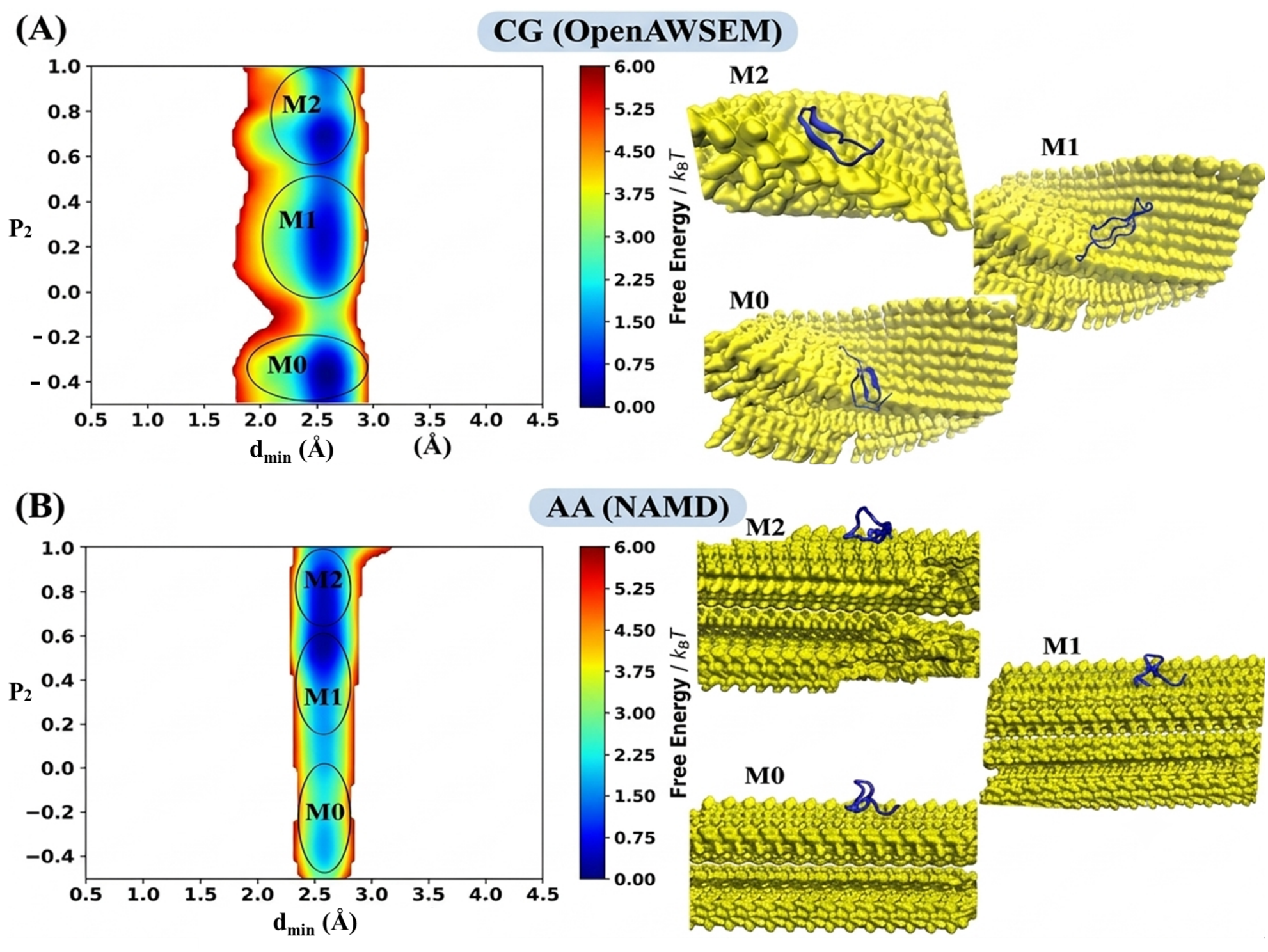
Comparison of monomer–fibril conformational landscapes in coarse-grained and all-atom simulations of the U-shaped Aβ42 fibril. **(A)** Coarse-grained (CG) and **(B)** All-atom (AA) conformational free-energy landscapes projected onto the minimum monomer–fibril heavy-atom distance, *d*_min_, and the orientational order parameter, *P*_2_. Three metastable conformational states, M0, M1, and M2, are identified in both simulations and correspond predominantly to perpendicular, intermediate, and parallel orientations of the monomer relative to the fibril axis, respectively. Representative structures for each macrostate are shown to the right of the corresponding free-energy landscape. The color scale represents the free energy in units of *k*_B_*T*, with blue indicating low-free-energy, highly populated regions and yellow-to-red indicating progressively higher-free-energy regions. In the structural representations, the fibril surface is shown in yellow and the adsorbed Aβ42 monomer in blue. The occurrence of corresponding M0, M1, and M2 states in both CG and AA simulations provides a common conformational basis for subsequent comparison of interstate transition probabilities and kinetic timescale mapping.

The two models differ quantitatively in their free-energy landscapes and macrostate populations. In CG, the populations follow M2 < M0 < M1 (24.1%, 33.9% and 42.0%). In AA, they follow M0 < M2 < M1 (18.2%, 39.1% and 42.7%). Two factors may contribute to these differences: the more limited sampling accessible to the AA simulations, and model-dependent structural fluctuations such as fibril twisting. Twisting is seen in CG but not in AA, which may reflect the backbone restraints applied in the AA simulations and the weaker side-chain–side-chain interactions in the CG model. Thus, agreement between the two models did not find identical equilibrium populations. The kinetic mapping in simulations contains a common set of structurally recognizable metastable states connected by comparable orientational transitions. To establish conformational-state representation, we next use the MSM transition probabilities between M0, M1, and M2 to quantitatively compare the kinetics of the CG and AA trajectories. By determining the relative time required for the two models to reproduce equivalent interstate transition probabilities, we obtain a conversion between the nominal CG simulation time and the corresponding atomistic kinetic timescale. This state-to-state kinetic mapping provides a physically motivated calibration of the accelerated dynamics inherent to the coarse-grained model.

Following the identification of corresponding macrostates in the CG and AA simulations, we next established a kinetic mapping^55^ between the two models by comparing transitions among the common states M0, M1, and M2. **Figure 7A and 7B** show the macrostate transition probability, flux network, and mean first-passage time (MFPT) obtained from the MSM of the CG and AA trajectories, respectively. The kinetic transition network framework was constructed by grouping the microstates into macrostates using PCCA+ analysis (Perron Cluster Cluster Analysis) (**SI-section 1.2**). Each matrix element, *P_ij_*(τ), represents the probability that a trajectory occupying macrostate *M_i_* transitions to macrostate *M_j_* over the selected MSM lag time, τ.

**Figure 7.**
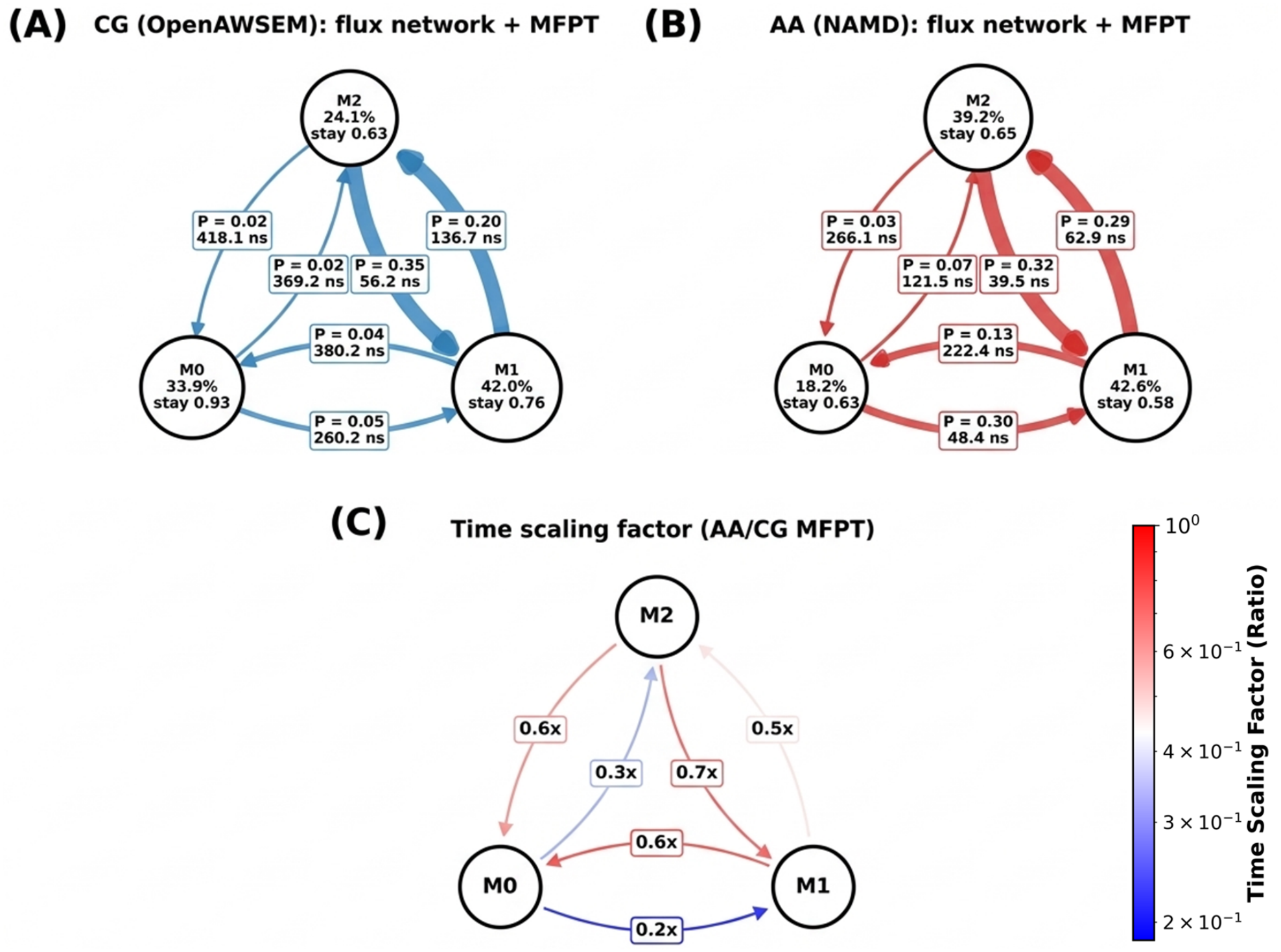
MSM-based Kinetic comparison of the three macrostates (M0, M1, M2) from coarse-grained (OpenAWSEM) and all-atom (NAMD, CHARMM36) simulations. (A) CG flux network and (B) AA flux network. Node labels give the equilibrium population and the self-transition (stay) probability. Arrow width is proportional to the flux, and each label gives the transition probability P at the MSM lag time and the mean first-passage time (MFPT) from state i to state j. (C) Time scaling factor, the ratio of CG to AA MFPT for each transition, on a log colour scale, 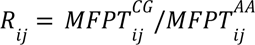, for each interstate transition. Values greater than unity indicate faster effective kinetics in the CG model relative to the AA model.

In **Figure 7**, both the CG and AA models resolve the same three macrostates, M0-to-M2, differently populated. In the CG model (**Figure 7A)**, M1 is the most populated state (42.0%), followed by M0 (33.9%) and M2 (24.1%). M0 is the most kinetically stable, with a stay probability of 0.93, whereas M1 (0.76) and M2 (0.63) are more labile. The AA (**Figure 7B**) network preserves the same three-state connectivity but redistributes the equilibrium weight. M1 remains the most populated state (42.7%), but M2 increases from 24.1% in CG to 39.1%, while M0 decreases from 33.9% to 18.2% and its stay probability falls from 0.93 to 0.63. This transition is more clearly shown in **Figure S11** where the transition probability and kinetic factors matrix for these three macrostates is plotted. To quantitatively relate the CG and AA timescales, we calculated the mean first-passage time (MFPT) for each directional transition between the three macrostates. The three macrostates generate *N*(*N* − 1) = 6 directional interstate transitions, an effective CG-to-AA scaling factor was obtained from the geometric mean of the six directional ratios,

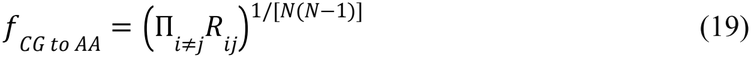

The geometric mean is appropriate here because the individual scaling factors span more than one order of magnitude and represent multiplicative time-conversion ratios. In both models, the largest flux, is the M1 ⇌ M2 exchange (thickest arrows). In CG, M2→M1 has P = 0.35 and MFPT = 56.2 ns, whereas the reverse M1→M2 has P = 0.20 and MFPT = 136.7 ns (2.4 times). In AA, M2→M1 has P = 0.32 and MFPT = 36.4 ns, and M1→M2 has P = 0.29 and MFPT = 70.7 ns (1.9 times). The M1 ⇌ M2 exchange is thus faster and more balanced in AA, consistent with the near-equal populations of the two states. The largest model dependence involves M0. In CG, every transition in-or-out of M0 is rare (P ≤ 0.05) and slow (MFPT = 260-418 ns). In AA, M0 is much better connected, particularly to M1 (M0→M1: P = 0.30, 47.7 ns in AA versus P = 0.05, 260.3 ns in CG; M1→M0: P = 0.13, 224.1 ns versus P = 0.04, 380.2 ns). M0→M2 (P = 0.07, 130.4 ns versus 0.02, 369.3 ns) and M2→M0 (P = 0.03, 267.2 ns versus 0.02, 418.1 ns) remain the weakest links in both models. Overall, CG MFPTs are 1.5-5.5 times longer than AA (**Figure 7C**). If CG were a uniform time rescaling of AA, all ratios would be equal. Instead, the ratios are transition-dependent: M1 ⇌ M2 exchange and entry into M0 fall within 1.5-1.9x, whereas exit from M0 is slowed by 2.8x (M0→M2) and 5.5x (M0→M1). These differences indicate that, although the CG and AA models share the same major orientational macrostates, the kinetic connectivity among these states is not uniformly preserved. Importantly, the transition network characterizes state-to-state connectivity at their respective MSM lag times and therefore serve primarily as a basis for the subsequent kinetic mapping rather than as a direct comparison of absolute transition rates. As shown in **Figure 7C**, the kinetic acceleration introduced by coarse graining is strongly state- and direction-dependent.

The geometric mean of the six directional ratios yields an effective scaling factor of approximately*f* ≈ 2. 23. Thus, this means one unit of nominal CG time corresponds, on average, to about 1/2.23 of AA time for these transitions. The CG time axis is therefore an effective, pathway-dependent time and not a physical one. The strong dependence on M0 exit suggests that CG changes the relative barrier heights, mainly the barrier for leaving M0, rather than simply rescaling time. This is consistent with the higher stay probability of M0 in CG, and it plausibly reflects the smoother CG energy surface (**Figure 6**), which lacks atomistic side-chain packing, hydrogen bonding and explicit solvent. The CG time axis is also an effective rather than physical time. These differences indicate that, although the CG and AA models share the same major orientational macrostates, the kinetic connectivity among them is not uniformly preserved by coarse-graining. We next examined whether this effective kinetic mapping produces physically consistent translational diffusion coefficients. Because the diffusion coefficient is inversely proportional to the relevant timescale, the CG diffusion coefficients were converted to approximate AA-equivalent values according to

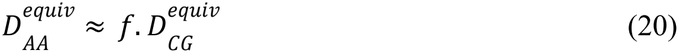

Using *f* = 2. 23 Using this relation, the trajectory-based CG diffusion coefficient values of 1.05 and 1.86 µm²/s become approximately 2.34 and 4.15 µm²/s. The segment-based values of 5.25 and 3.95 µm²/s become approximately 11.7 and 8.81 µm²/s. Using 1 µm²/s = 10⁻⁸ cm²/s, the scaled values span 2.3–11.7 × 10⁻⁸ cm²/s. This largely overlaps the segment-resolved AA range of 2.4–19.3 × 10⁻⁸ cm²/s (**Table S1**). The MFPT-based scaling therefore brings the CG diffusion into quantitative agreement with the AA simulations, which is expected because the MFPT factor reflects macrostate transition kinetics rather than local diffusion along the fibril. Together, the MSM analysis shows that the CG and AA models preserve a common network of surface-associated orientational states while exhibiting nonuniform kinetic acceleration among individual transitions. Despite this pathway dependence, the effective scaling factor derived from the MFPT ratios brings the CG diffusion coefficients into the range independently sampled by the AA simulations. These results support the use of the CG model for describing long-timescale monomer transport on the fibril surface, while emphasizing that its kinetic acceleration is an effective, pathway-dependent consequence of coarse graining rather than a single microscopic time rescaling.

## 4. DISCUSSIONS

### 4.1 Structural Polymorphism Remodels the Surface Diffusion Landscape

Amyloid polymorphism extends beyond differences in fibril architecture and fundamentally reshapes the effective free-energy landscape experienced by monomers during surface diffusion. Although the U-shaped and S-shaped fibrils are composed of the same Aβ42 sequence, their distinct surface geometries create different interaction environments that govern monomer adsorption, orientation, and lateral mobility^9,56^. Our results indicate that monomers do not diffuse across a homogeneous fibril surface; rather, they explore a heterogeneous landscape containing multiple metastable states, local energy minima, and kinetic barriers whose characteristics depend strongly on fibril polymorph^27^. The combined study CG and AA based on minimum-distance (d_min_) and PCA-based P₂ analysis provides a structural description of this heterogeneous landscape by simultaneously capturing monomer–fibril proximity and monomer orientation relative to the fibril stacking axis. The subsequent tICA and MSM analyses reveal that the sampled configurations are organized into distinct dynamical states rather than forming a single continuous diffusion pathway. The U-shaped fibril exhibits a broader landscape in CG compared to AA, including parallel, intermediate, and perpendicular orientational states, whereas the AA simulation trajectories predominantly favors parallel and intermediate configurations with lower probability of perpendicular orientation **Figure 6**. The presence of an additional intermediate state in the U-shaped polymorph indicates that its surface architecture provides additional accessible conformational states and metastable configurations. Importantly, the diffusion behavior cannot be explained by monomer orientation alone. Even when monomers adopt comparable parallel orientations, substantial differences in diffusion coefficients are observed between the two polymorphs. This indicates that local surface topology and interaction heterogeneity contribute independently to the diffusion process. Rougher regions of the fibril surface, particularly those associated with the U-shaped N-terminal region, can generate multiple shallow interaction wells that transiently stabilize adsorbed monomers. Repeated contact formation and local minima increases the effective barriers for translational movement and consequently reduces surface mobility **Figure S3**. In contrast, smoother surface regions provide a more homogeneous interaction environment, allowing monomers to undergo more continuous Brownian-like motion along the fibril axis. The orientation of the monomer further modulates this process. Parallel configurations generally display higher mobility because the monomer experiences a different contact geometry and reduced steric hindrance during translation along the fibril surface. Perpendicular configurations, in contrast, can establish stronger or more localized contacts with the fibril, increasing friction and restricting translational motion. However, the observation of both fast and slow diffusion within the same orientational class demonstrates that orientation is not the sole determinant of mobility. Differences in the intrinsic conformation of the monomer and its local surface environment introduce additional kinetic heterogeneity^57,58^. This effect is particularly evident for the intermediate states of the U-shaped fibril, where distinct diffusion behaviors suggest that monomer conformational flexibility contributes to the accessibility of different kinetic pathways. The MSM-derived free-energy landscape provides a useful framework for interpreting these observations. Highly populated states correspond to favorable regions of the effective landscape, whereas transitions between states require the monomer to cross kinetic barriers associated with changes in orientation, contact distance, local surface structure, or molecular conformation^59^. The differences in state populations and transition pathways between the CG and AA demonstrate that fibril architecture determines the orientation and organization of the diffusion landscape. Taken together, these findings establish a hierarchical relationship between amyloid structure and monomer transport. At the largest scale, polymorphic fibril architecture determines the overall geometry of the surface. At the intermediate scale, surface roughness and local topology generate heterogeneous interaction environments and energy barriers^60,61^. At the molecular scale, monomer orientation and intrinsic conformation determine how individual molecules interact with these local environments. The resulting coupling between these structural factors controls the accessibility, stability, and interconversion of diffusion states. This mechanism provides an important connection between fibril polymorphism and secondary nucleation. Lateral diffusion along an amyloid surface is required for monomers to encounter favorable aggregation-competent regions and to form productive intermolecular contacts. Therefore, a polymorph that promotes rapid and persistent surface migration may increase the probability of productive encounters, whereas a surface containing deep or numerous local traps may retain monomers but restrict their ability to reach nucleation-competent configurations. Consequently, amyloid polymorphism can influence aggregation kinetics not simply by changing the static structure of the fibril, but by remodeling the dynamic free-energy landscape through which monomers move.

### 4.2 Hypothesis on the Dynamic Contact Friction Model

The fibril surface heterogeneity influences monomer transport through a hierarchical mechanism that extends beyond simple adsorption strength. Based on our observations, we propose a mechanistic framework, termed the Dynamic Contact Friction Model (DCFM), to explain how structural polymorphism translates into differences in surface diffusion^27^. Aβ monomer diffusion along the fibril surface can be viewed as a sequence of elementary contact-renewal events rather than as continuous sliding. During each forward step, contacts at the rear of the monomer transiently break, allowing a small displacement along the fibril axis, while new contacts form at the leading edge. The transient breaking and reformation of contacts continuously perturb the interfacial force network and generate resistance to monomer displacement. Accordingly, dynamic friction reflects not only the number of contacts but also their interaction strength and persistence time. Therefore, surfaces that promote longer-lived or stronger contacts require slower contact turnover and exhibit larger effective friction and reduced monomer mobility. This framework provides a direct molecular connection between fibril-surface geometry, contact-breaking/ formation dynamics, and the emergent one-dimensional stochastic transport of Aβ monomer.

The contact map probability provided a molecular interaction for the DCFM. The fast-diffusion states fewer for more localized monomer fibril contacts, corresponding to lower contact probability and higher mobility. In the intermediate state, an increment in contact and rearrangement indicate higher dynamic friction. The slow state exhibits more extensive contact probability involving both terminals, consistent with more interfacial resistance and higher DCF. The model begins with surface geometry in **Figure 8**. The association and surface interaction of Aβ monomer with its dynamics along the fibril surface. Different amyloid polymorphs present distinct nanoscale topographies characterized by variations in curvature, surface roughness, and residue exposure. These structural features define the physical environment encountered by an approaching monomer and determine the distribution of favorable adsorption sites. This can be intuitively compared to skiing when skis are aligned parallel to the slope, the contact area and friction are minimal, leading to faster motion. When skis are tilted or perpendicular, the contact area increases, and friction becomes larger, slowing movement. At the molecular level, a perpendicular monomer has a larger contact area with the fibril surface, leading to stronger friction and slower diffusion, while parallel orientations reduce contact and allow faster motion. Our simulations show that monomers occupy only a limited number of energetically favorable orientations rather than sampling all possible configurations. The S-shaped fibril predominantly stabilizes parallel and perpendicular states, whereas the U-shaped fibril additionally supports a stable intermediate orientation, reflecting a broader conformational landscape. This orientational selectivity is dictated by surface architecture, which optimizes favorable interactions while minimizing steric conflicts. Once adsorbed, the monomer establishes a characteristic contact topology with the fibril surface. Different orientations generate distinct residue–residue contact networks, while even identical orientations can exhibit different diffusion coefficients, indicating that contact organization, rather than orientation alone, governs molecular mobility. Unlike hydrodynamic friction, this resistance arises from the energetic cost of breaking and reforming monomer–fibril contacts. Surfaces with more extensive or stable interactions require greater contact reorganization, increasing friction and slowing diffusion, whereas weaker or more transient contacts facilitate faster motion. The reduced mobility observed on the rough U-shaped N-terminal surface is therefore consistent with enhanced contact friction generated by its heterogeneous interaction landscape. Repeated contact rearrangement also creates periodic energy barriers along the diffusion pathway. Each contact configuration represents a metastable state separated by activation barriers associated with contact exchange. Consequently, rougher surfaces produce a more corrugated free-energy landscape with frequent transient trapping, whereas smoother surfaces allow more continuous translational motion. Within this dynamic contact friction model, the diffusion coefficient arises from the balance between contact stability and turnover rather than from adsorption strength alone. Efficient surface diffusion requires interactions that are sufficiently stable to retain the monomer on the fibril surface while remaining sufficiently dynamic to permit rapid contact exchange. These contacts continuously break and reform as the monomer diffuses, making surface transport a dynamic process of repeated contact rearrangement rather than simple sliding. Together, surface geometry, orientational selection, contact topology, dynamic contact rearrangement, and the resulting periodic energy barriers collectively determine monomer mobility.

**Figure 8.**
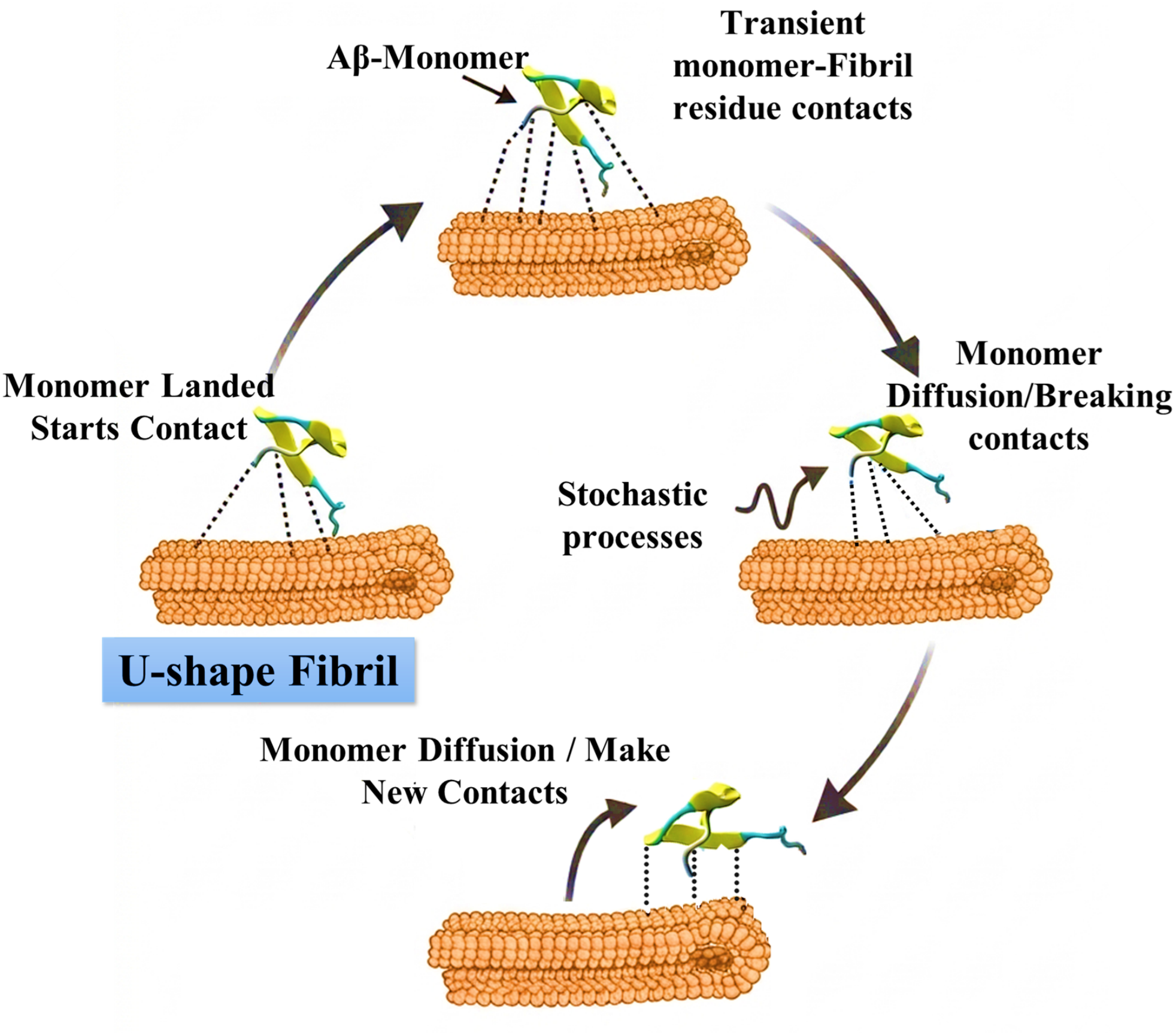
The monomer dynamics contact friction model workflow on a mature U-shape fibril surface. An Aβ monomer lands on the fibril surface and starts forming contacts (left). Dotted lines mark transient monomer fibril residue contacts (top). Stochastic fluctuations then break or reorganize some of these contacts, loosening the monomer’s attachment while it keeps lateral mobility (right). The monomer then moves along the fibril axis and forms new contacts with neighbouring surface residues (bottom).

## 5. CONCLUSIONS

Fibril surfaces catalyzed the formation of new aggregates in a process separate from primary nucleation, and the surface-mediated pathway thought to spread Aβ42 aggregates in Alzheimer’s disease. Here, CG (coarse-grained) OpenAWSEM molecular dynamics simulations were used to examine, the surface of a pre-formed Aβ-42 fibril controls the orientation, mobility and contacts of an adsorbed monomer. Monomer mobility is not determined by adsorption alone. It depends on the monomer’s orientation relative to the fibril axis, on its internal conformation, and on the local fibril surface. The S-shaped fibril mainly supports parallel and perpendicular orientations, whereas the U-shaped fibril surface provides a distinct topographical environment behaviour where the monomer is found in parallel, perpendicular and intermediate orientations with fast and slow both diffusion nature. Parallel monomers generally diffuse faster than perpendicular ones, but diffusion coefficients still vary widely within each orientational class. The orientation and surface topography both are necessary to explain the mobility of monomers on fibril surface. The N-terminal surfaces are rougher than the C-terminal surfaces, and the U-shaped N-terminal surface is the roughest and shows the slowest diffusion. Not only the roughness but the extensive and persistent residue-level contacts made slow diffusion. The Dynamic Contact Friction Model (DCFM) proved that surface transport is a stochastic sequence of contact-breaking and contact-forming events, and mobility is set by contact persistence and turnover rather than by binding strength alone. The MSM analysis identified three shared orientational macrostates (M0, M1, M2) on the U-shaped fibril in both CG and AA simulations. Hence this indicates that the CG model preserves the main association modes and orientational dynamics. The macrotate populations and transition kinetics differ between the models in a pathway-dependent manner, with an effective CG-to-AA scaling factor (2.23) the diffusion coefficient falls within the range sampled by the AA simulations. Overall, these results provide a mechanistic framework linking fibril polymorphism, surface roughness, and contact dynamics to monomer transport on fibril surfaces. Future studies combining molecular dynamics simulations with experimental measurements of surface binding, diffusion, and secondary nucleation kinetics will be important for determining how fibril polymorphism translates into differences in aggregation rates and amyloid propagation.

## AUTHOR CONTRIBUTIONS

**Guan-Fang Wang:** Investigation; writing original draft; visualization; formal analysis; data curation; methodology; validation; software.

**Omkar Singh:** Investigation; writing original draft; visualization; formal analysis; data curation; methodology

**Min-Yeh Tsai :** Writing; review and editing; writing original draft; conceptualization; investigation; funding acquisition; resources; supervision; methodology; validation; formal analysis; software.

## ACKNOWLEDGMENT

This work was supported by the National Science and Technology Council (NSTC), Taiwan, Grant No. NSTC 113-2628-M-194-001-MY3. O.S. would like to thank the National Science and Technology Council (NSTC), Taiwan for the fellowship (Grant No. NSTC 115-2811-M-194-001). We thank the Academia Sinica Grid Computing Centre (ASGC) DiCOS Taipei, Taiwan for providing computational and storage resources.

## Declaration of AI-Assisted Tools

During the preparation of this manuscript, the authors used ChatGPT (OpenAI) solely to assist with grammatical refinement, language editing, improvement of readability, reorganization of the authors’ original text, and preparation of conceptual schematic illustrations. All scientific data and quantitative results reported in this work were obtained exclusively from the computational simulations and analyses described in the Methods section. Generative AI was not used to generate, modify, or enhance scientific data or research results. All AI-assisted content was carefully reviewed and verified by the authors, who take full responsibility for the scientific accuracy, integrity, and content of the manuscript.

## Code Availability

The in-house Python package, **pyAggreg**, developed for the analysis of amyloid aggregation and monomer diffusion dynamics, is available at https://github.com/MYTLab/pyAggreg. In particular, the Jupyter notebook implementing the MSM-based kinetic time mapping between coarse-grained and all-atom simulations is available at https://github.com/MYTLab/pyAggreg/blob/main/notebooks_Kinetic_Time_Mapping.ipynb.

These computational resources are provided to facilitate the reproducibility and further application of the analysis methods presented in this work.

