## Supporting Information for "Structural Polymorphism Modulates Surface Diffusion and Secondary Nucleation on Amyloid-β Fibrils: Insights From Molecular Dynamics Simulations"

*[*]Corresponding author: Min-Yeh Tsai (myt@ccu.edu.tw)*


Dec 29th, 2026

### 1.0 Construction of Fibril:

We designed the protein fibril at atomic resolution using the Python CreateFibril.py script. The initial protein structure was provided as a PDB (2lmn.pdb) file through the -f option; for example, -f 2LMN.pdb specifies the corresponding starting structure. The protein chains to be incorporated into the fibril were selected using the -c parameter. Thus, the designation -c 2, 3 identifies chains 2 and 3 of the monomeric structure for subsequent replication and extension. The number of successive copies generated along the fibril axis was controlled using the -r parameter. In this case, -r 30 was used to produce 30 repeated units for each selected chain. The relative orientation of neighboring monomers during fibril assembly was defined by the -a parameter, with an angle of 0° (-a 0) corresponding to no additional rotational displacement between successive units. The structural dimensions of the starting protein were specified using the -nr option, which denotes the number of amino-acid residues in the monomer. For this structure, we used -nr 32 to indicate a 32-residue protein. The position and residue associated with the fibril axis were defined using the -fp parameter. Specifically, we assigned the axis using the coordinates -0.062, -7.195, 14.462 together with residue position 26. Accordingly, the complete command used to generate the fibrillar model was python CreateFibril.py -f 2LMN.pdb -c 2,3 -r 30 -a 0 -fp -0.062, -7.195, 14.462, 26 -nr 32. Collectively, these parameters define the starting atomic structure, the chains subjected to replication, the number of fibril repeats, the rotational orientation of successive monomers, the length of the protein sequence, and the location of the fibril axis, thereby enabling the construction of an extended atomic model of the amyloid fibril.

### Figure S1. U-shaped Fibril Surface

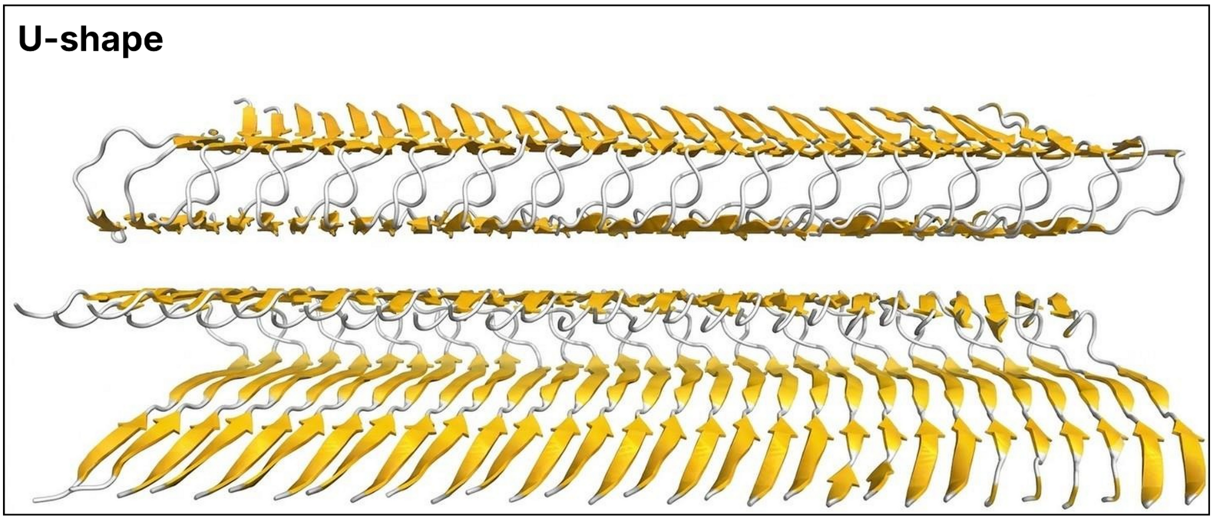


**Figure S1.** Initial structures of U-shaped fibril surfaces, each consisting of 30 monomer chains.

**Figure S2.**

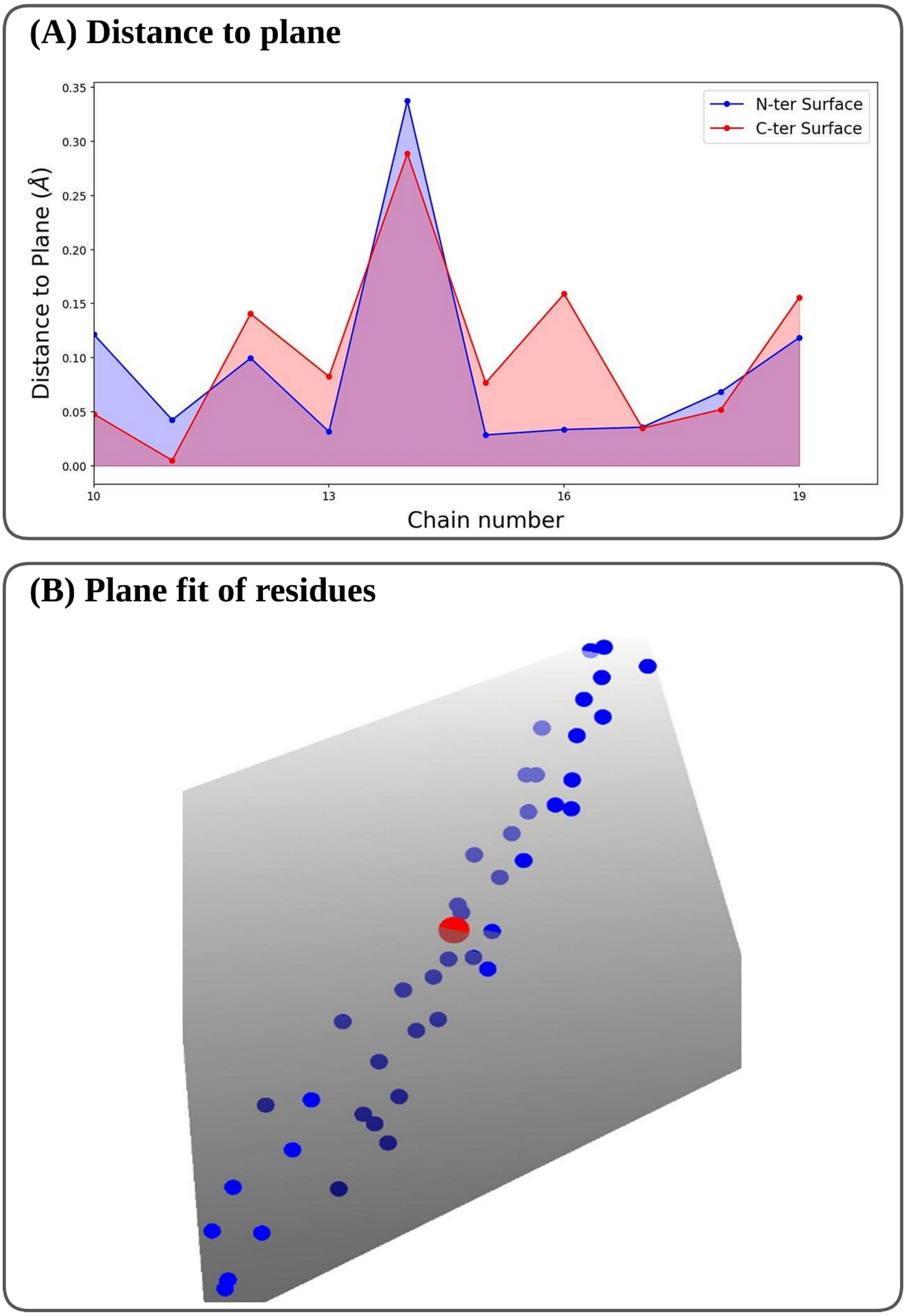



**Figure S2. (A)** Distance of the N-terminal (N-ter) and C-terminal (C-ter) surfaces from the reference plane as a function of chain number. The blue and red curves represent the N-ter and

C-ter surfaces, respectively, with the shaded regions highlighting their spatial deviations from the plane. The variation in distance along the chain indicates that the molecular surface is not perfectly planar, with the largest displacement observed around chain 14. **(B)** The schematic of the surface roughness shows an optimized plane intersecting the fibril structure to calculate the RMS distance of the $C\alpha$ atoms (blue) and the geometric center of $C\alpha$ (Red) at the intersection.

**Figure S3.**

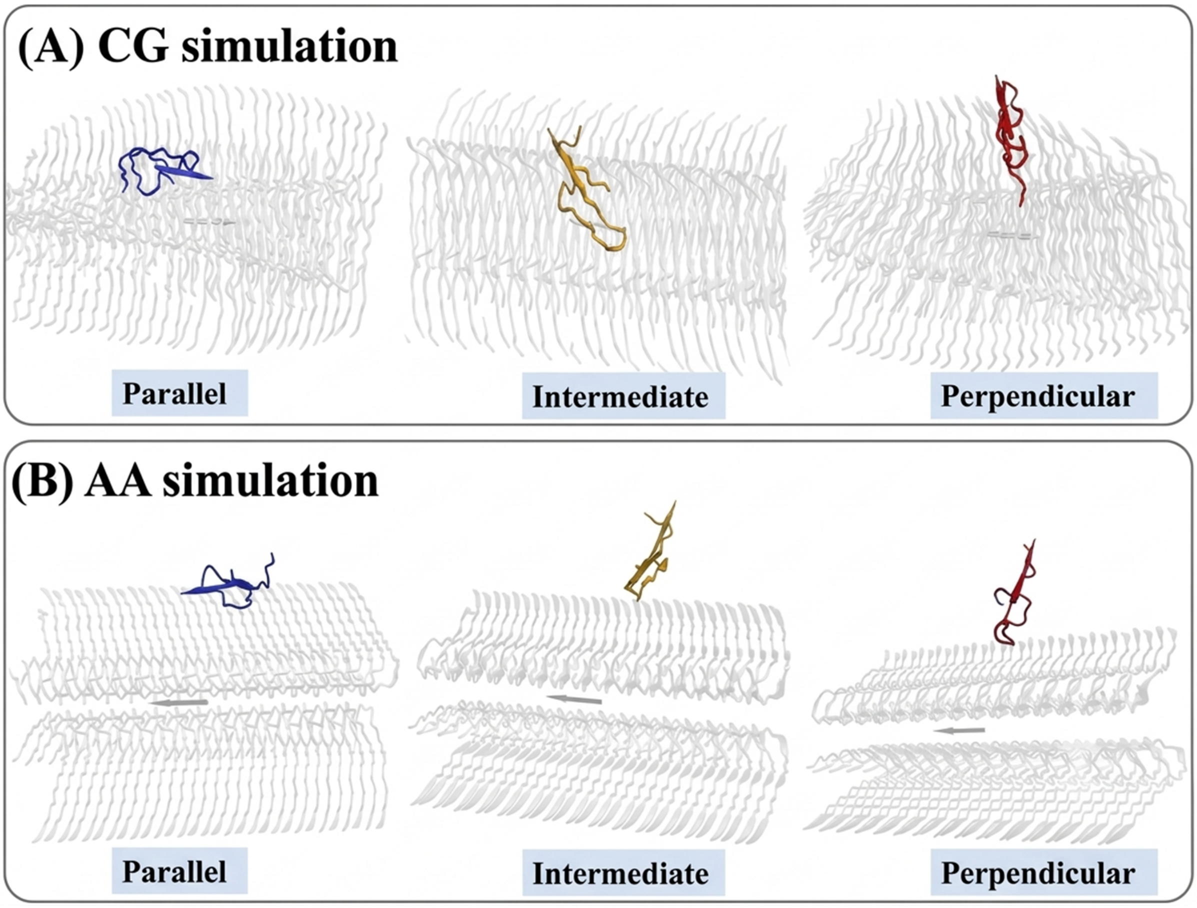


**Figure S3.** Molecular eigenvector representation of fibril and monomer binding to the fibril surface in different orientations. The monomer is shown in blue, orange, and red for the parallel, intermediate, and perpendicular binding configurations, respectively, while the fibril surface is shown in gray. (A) Top-view representations illustrating the spatial position and orientation of the monomer relative to the fibril surface with coarse-grained models. (B) Top-view representations showing the corresponding orientation of the monomer with respect to the fibril axis with an all-atom model. The molecular eigenvectors obtained from the MD simulations characterize the dominant collective motions and orientational behaviour of the monomer–fibril complexes.

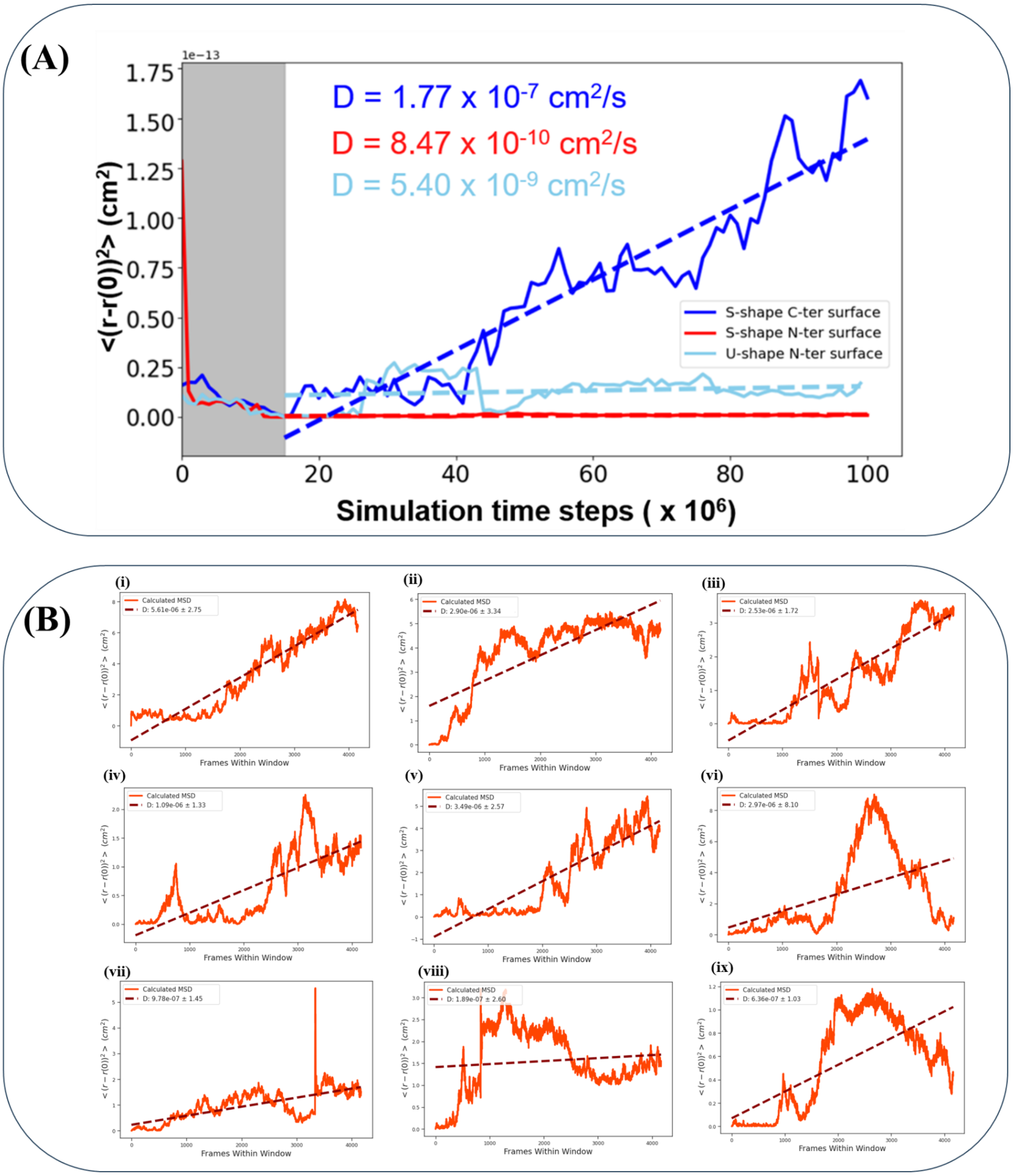


**Figure S4.** Mean Squared Displacement (MSD) profiles as a function of time in the CG trajectory. The upper panel image shows the diffusion coefficient throughout the trajectory. The lower panel shows the segment-based mean-square displacement profile across the trajectories (A–I).

#### 1.1 All-atom Molecular Dynamics Simulation:

We performed all-atom MD simulations using the NAMD package (version 3.0.1). We used the CHARMM36 force field throughout the study. We constructed the initial conformation (PDB ID: 2LMN) using the method described above. The constructed systems were solvated with the TIP3P water model in a cubic box of size ~190 × 190 × 190 Å and neutralized with $Na^+$ and $Cl^-$ for the entire molecule; therefore, the system contained a total of 658920 atoms (including water molecules and ions). The system was minimized in energy for 2,000 steps. As a whole, it was further energy-minimized for 5000 steps and followed by 5000000 steps of NVT equilibration at 300 K. The simulation protocol is detailed as follows. The Langevin bath was adopted for the constant temperature simulation with a damping coefficient of 2 fs. The NPT ensemble (pressure set at 1 atm) was performed using the Langevin piston method with an oscillation period coefficient and a damping coefficient of fs. We completed 1.4 μs of production MD simulation time steps with restraints on the fibril's heavy atoms. The simulations used the SETTLE algorithm with a 2 fs integration time step, which constrains only the backbone heavy atoms of the fibril surface in the system. Moreover, a periodic boundary condition was employed to eliminate surface effects. Finally, the full electrostatics were calculated using Particle-Mesh Ewald summation.

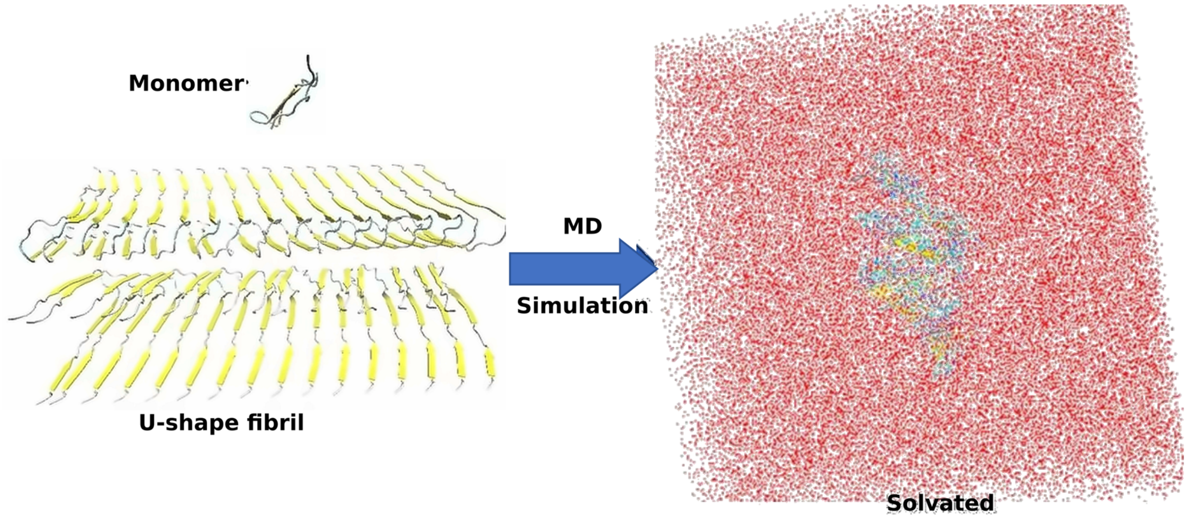


**Figure S5.** Schematic representation of the molecular dynamics (MD) simulation setup of the U-shaped fibril. The isolated monomer and preassembled U-shaped fibril structure are shown on the left. The fibril structure was subjected to MD simulation after solvation in an explicit solvent environment, as illustrated on the right. The solvated system was subsequently used for equilibration and production MD simulations to investigate the structural stability and molecular interactions of the fibril.

#### 1.2 MSM and Time Mapping Analysis Method:

The high-dimensional Cartesian coordinates of the N atoms $R(t) \epsilon R^{3N}$ cannot be directly analysed due to the dimensionality. For this, we have used two-dimensional features to capture the monomer characteristics on the fibril surface for the CG and AA trajectories. The grid space has been defined as the minimum distance between the fibril and monomer and the numeric order parameter ($P_2$), which is the collective alignment of specific structural vectors. The Boltzmann relation equation used for the free energy surface:

$$G(x,y) = - k_B \, T \ln P(x,y)$$

Where x and y are the collective features. The free energy surface of the trajectory coordinates $d_{min}$ and $P_2$. Further, the kinetic network framework was constructed by grouping thousands of highly fluctuating microstates into macrostates using PCCA+ analysis. Microstates were grouped into kinetically metastable macrostates by Perron Cluster- Cluster Analysis (PCCA+) on the reversible MSM transition matrix $P(\tau)$. The method uses the first eigenvectors of $P(\tau)$, where $m = 3$ is the number of macrostates, which carry the slow dynamics. The transition dynamics were modeled in a microstate transition matrix that decomposes the eigenvectors ($\psi_k$) and eigenvalues ($\lambda_k$).

$$p\psi_k = \lambda_k \, \psi_k, \text{ where, } 1 = \lambda_1 > \lambda_1 \ldots\ldots\ldots\ldots\ldots > \lambda_n$$

The mapping kinetics are computed based on the MFPT calculation; it computes the mean number of steps required for the transition between the states. Further, it maps these states using the model-specific frame duration. The internal transport flux passes between individual microstate clusters.

$$MFPT_{(I\text{-}J)} = <T_{I\text{-}J}>_{Frame} \times (stride \times \Delta t)$$

It aggregates the micro-flux elements to the macrostate and normalizes net flux by starting basin population values. The effective macrostate transition time mapping for the GC is significantly shorter than the all-atom transition. Mathematically, this bridges the kinetic time map data in CG directly onto AA timelines with a continuous-time rate matrix scaled by the dynamics acceleration factor ($\alpha$).

$$\tau_{I \rightarrow J}^{AA} = \frac{1}{\alpha} (\tau_{I \rightarrow J}^{CG})$$

### Figure S6.

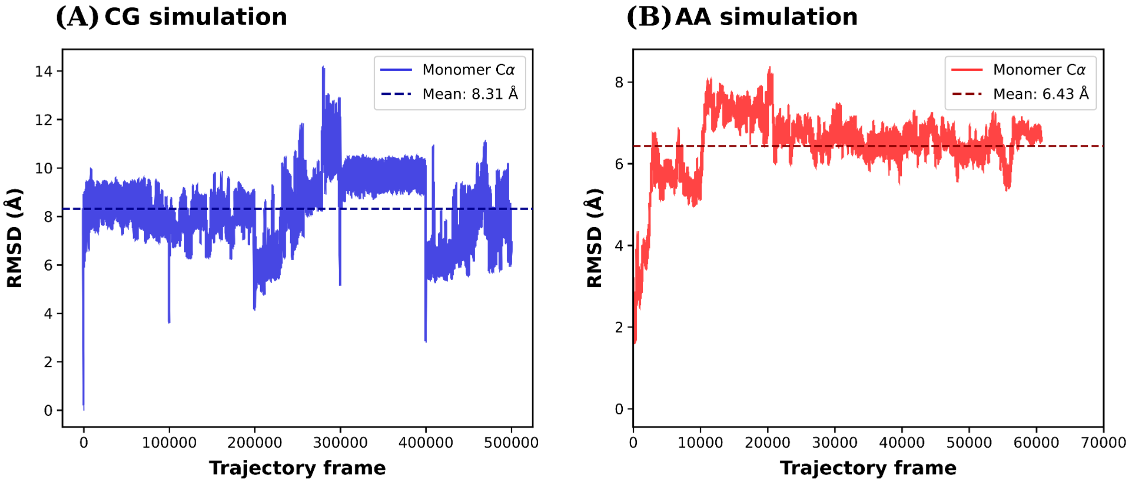


**Figure S6. Time average of root mean square deviation of monomer in coarse-grained and all-atom simulations of the U-shaped Aβ42 fibril.**

In **(A),** the CG-simulation RMSD fluctuates considerably throughout the trajectory, with an overall mean value of approximately 8.31 Å (dashed line). The structure initially remains around 8–9 Å, then shows several periods of larger fluctuations, particularly around trajectory frames 200,000–300,000, where the RMSD exceeds 10 Å. Later, the RMSD decreases and continues to fluctuate, indicating substantial conformational changes and relatively lower structural stability. In **(B)** AA-Simulation**,** the RMSD initially increases rapidly from near 0 Å and reaches approximately 5–6 Å, followed by a rise to around 7–8 Å during the early part of the simulation. After approximately 20,000 frames, the RMSD stabilizes and fluctuates mainly around 6–7 Å, with a mean value of approximately 6.43 Å. It was observed that the AA simulation appears more structurally stable, while the CG model samples a broader range of conformations and exhibits larger RMSD fluctuations. It is suggested that OpenAWSEM predicts greater conformational flexibility or structural rearrangement than the NAMD/CHARMM36 all-atom simulation.

**Figure S7.**

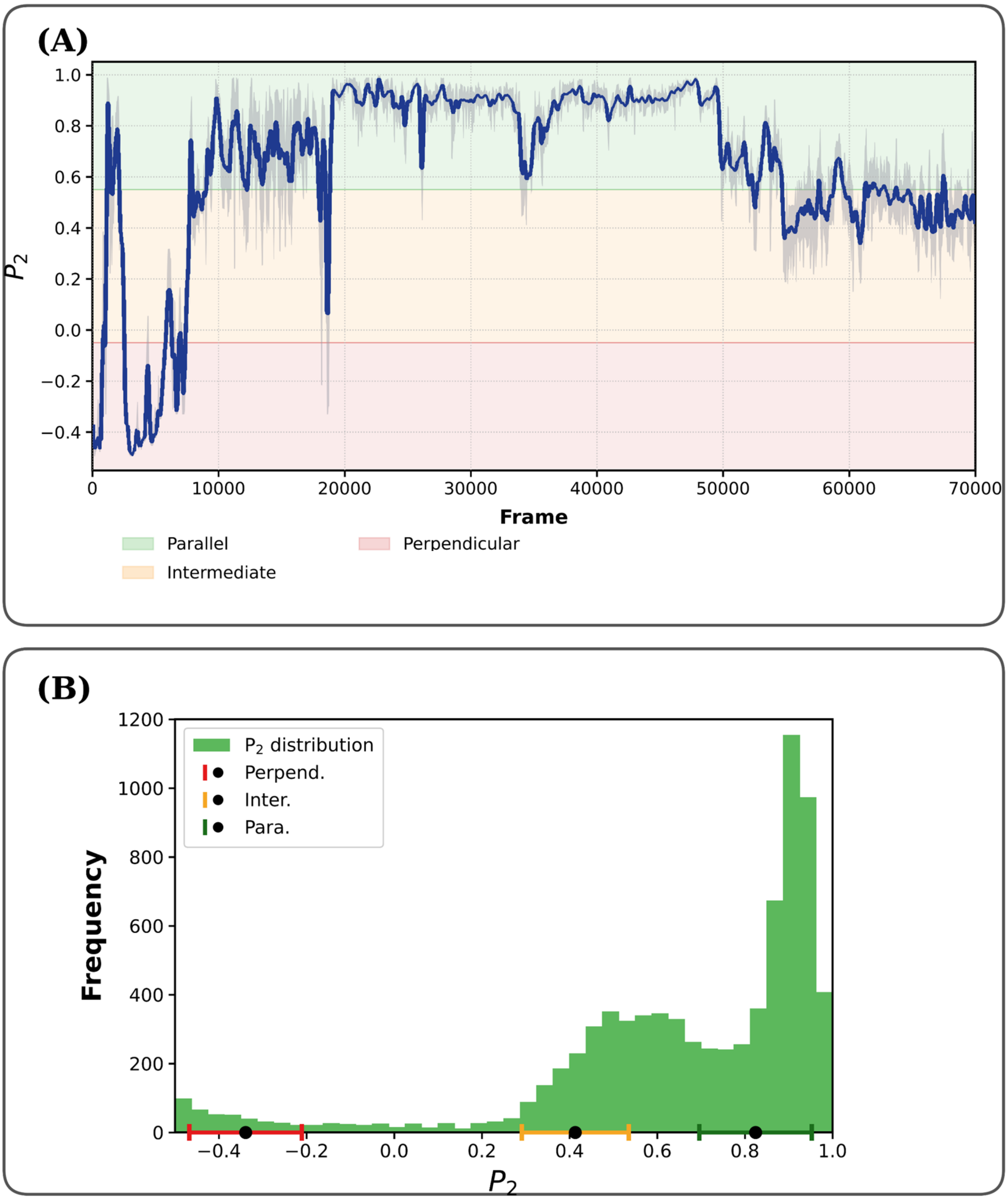


**Figure S7.** (A) Time evolution of the nematic order parameter, $P_2$, along the all-atom simulated trajectory frames, showing the three orientational states: parallel (light-blue), intermediate (orange), and perpendicular (pink). (B) Corresponding frequency distribution of P2 values on the U-shaped surface. Colored markers indicate the characteristic $P_2$ values associated with perpendicular (red), intermediate (orange), and parallel (green) orientations. The all-atom analysis indicates that intrinsic monomer conformation also modulates the orientation, resulting in distinct mobility among parallel, intermediate, and perpendicular states. The frequency distribution plot showed that the monomer was found to be more in parallel and intermediate states and less in the perpendicular state. From an all-atom simulated trajectory, we also found that amyloid polymorphism can regulate surface-mediated transport and potentially influence secondary nucleation.

**Figure S8.**

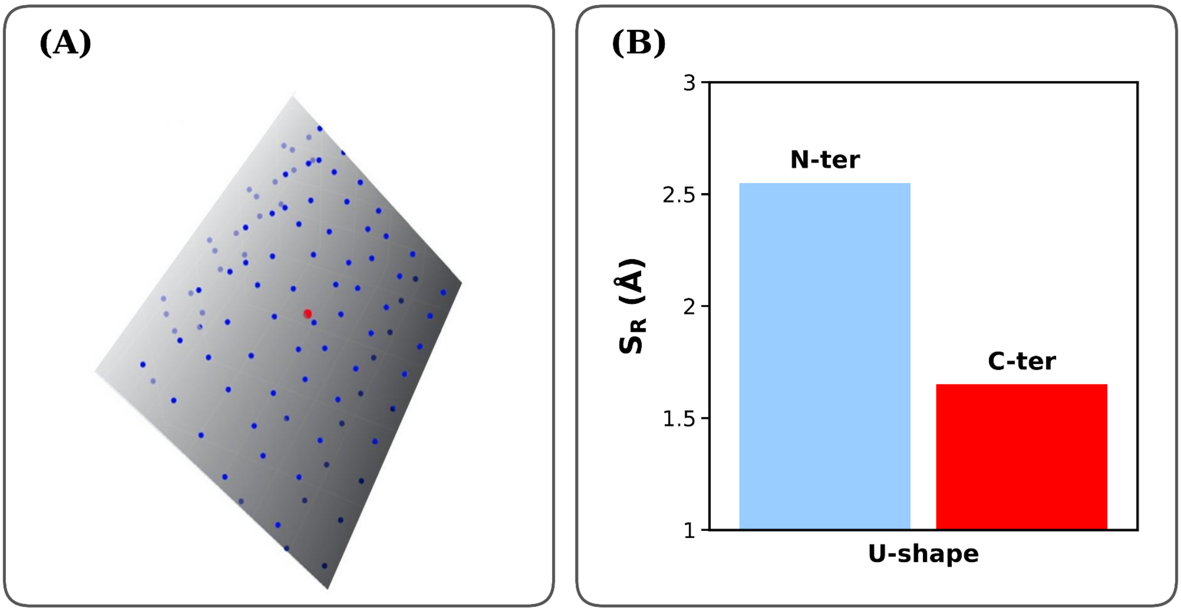


**Figure S8. (A)** Schematic of surface roughness from an all-atom simulation, showing an optimized plane intersecting the fibril structure to calculate the RMS distance of the Cα atoms (blue) and the geometric center of Cα (Red) where the optimized plane intersects. **(B)** Comparison of the surface roughness parameter, SR, at the N-terminal and C-terminal regions, showing a higher roughness at the N-terminal region (~2.55 Å) than at the C-terminal region (~1.61 Å). The all-atom simulation trajectory also showed a similar trend: the N-terminal region exhibits greater surface roughness/variation than the C-terminal region, suggesting that the two ends of the U-shaped structure have different surface characteristics.

**Figure S9.**

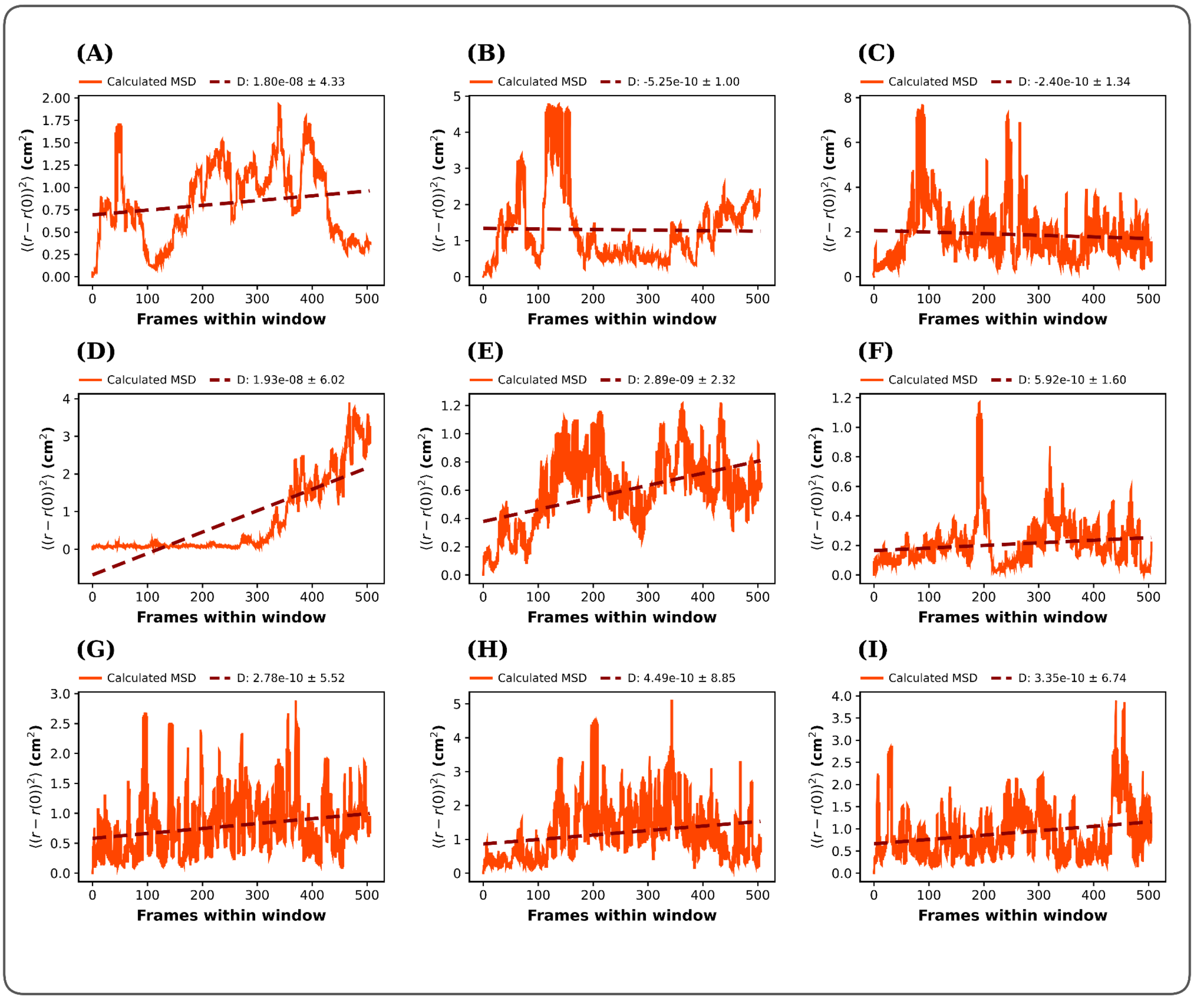


**Figure S9.** Mean Squared Displacement (MSD) profiles as a function of frame windows across the segments of all-atom simulation trajectories (A–I). The diffusion behaviour of the monomer on the U-shaped fibril surface showed that the monomer peptide persistently aligned in parallel and intermediate states, with a $P_2$ value, and was less diffuse than in the perpendicular state.

**Figure S10.**

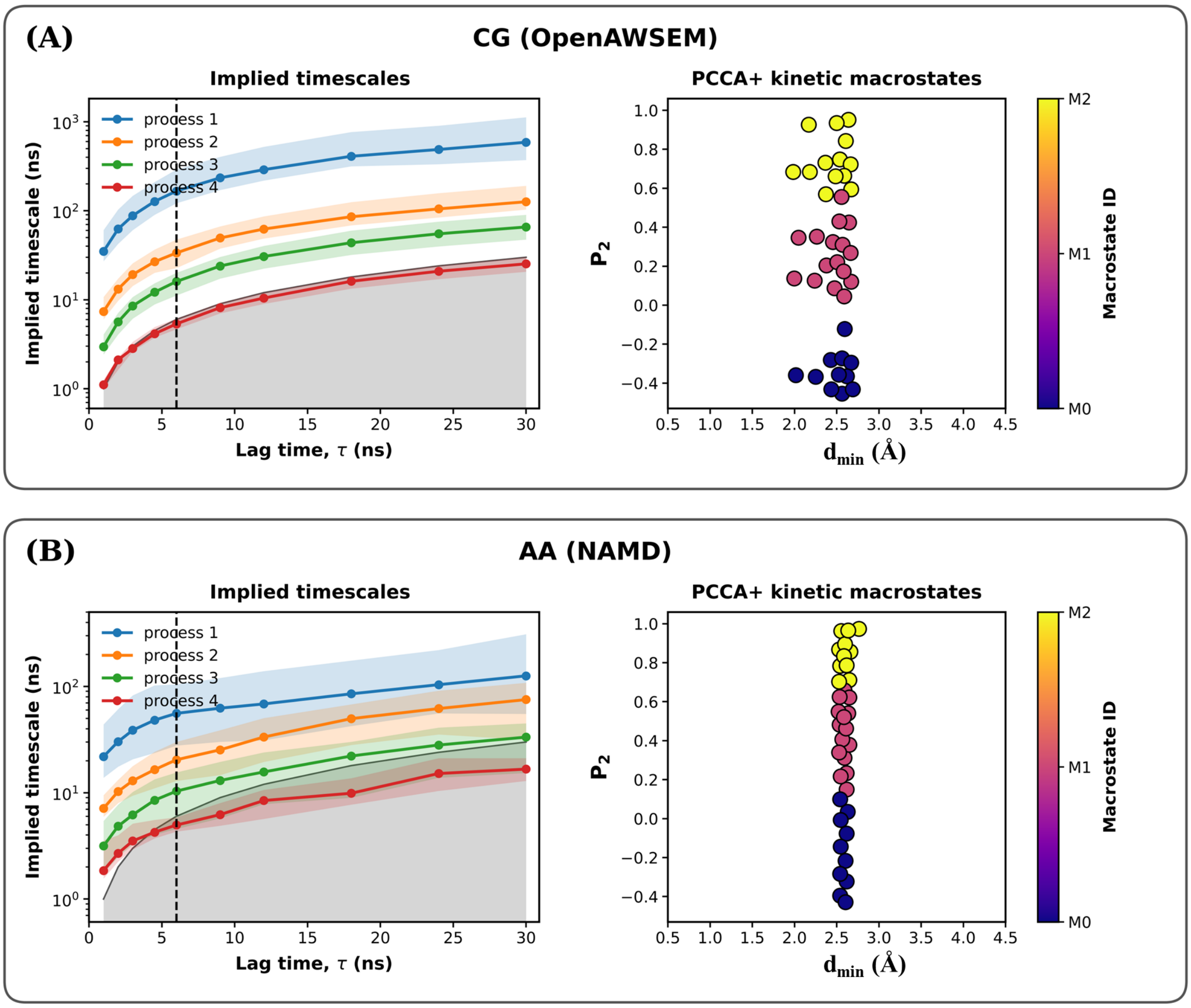


**Figure S10. MSM validation and kinetic macrostates for the CG and AA simulations.**

(A) CG (OpenAWSEM) and (B) AA-NAMD. **(Left)**: implied timescales of the four slowest processes as a function of the MSM lag time, $\tau$. The grey region marks timescales equal to or shorter than the lag time. The dashed vertical line marks the lag time chosen for the MSM. In both models, processes 1-3 lie above the grey region and become nearly independent of $\tau$, whereas process 4 lies on or near the lag-time line. Three slow processes therefore stand out, consistent with the three kinetic macrostates used in the analysis. **(Right)**:

PCCA+ kinetic macrostates projected onto the monomer orientational order parameter $P_2$ and the minimum heavy-atom distance between the monomer and the fibril, d_min. Each point is coloured by its macrostate (M0, M1 or M2).

**Figure S11.**

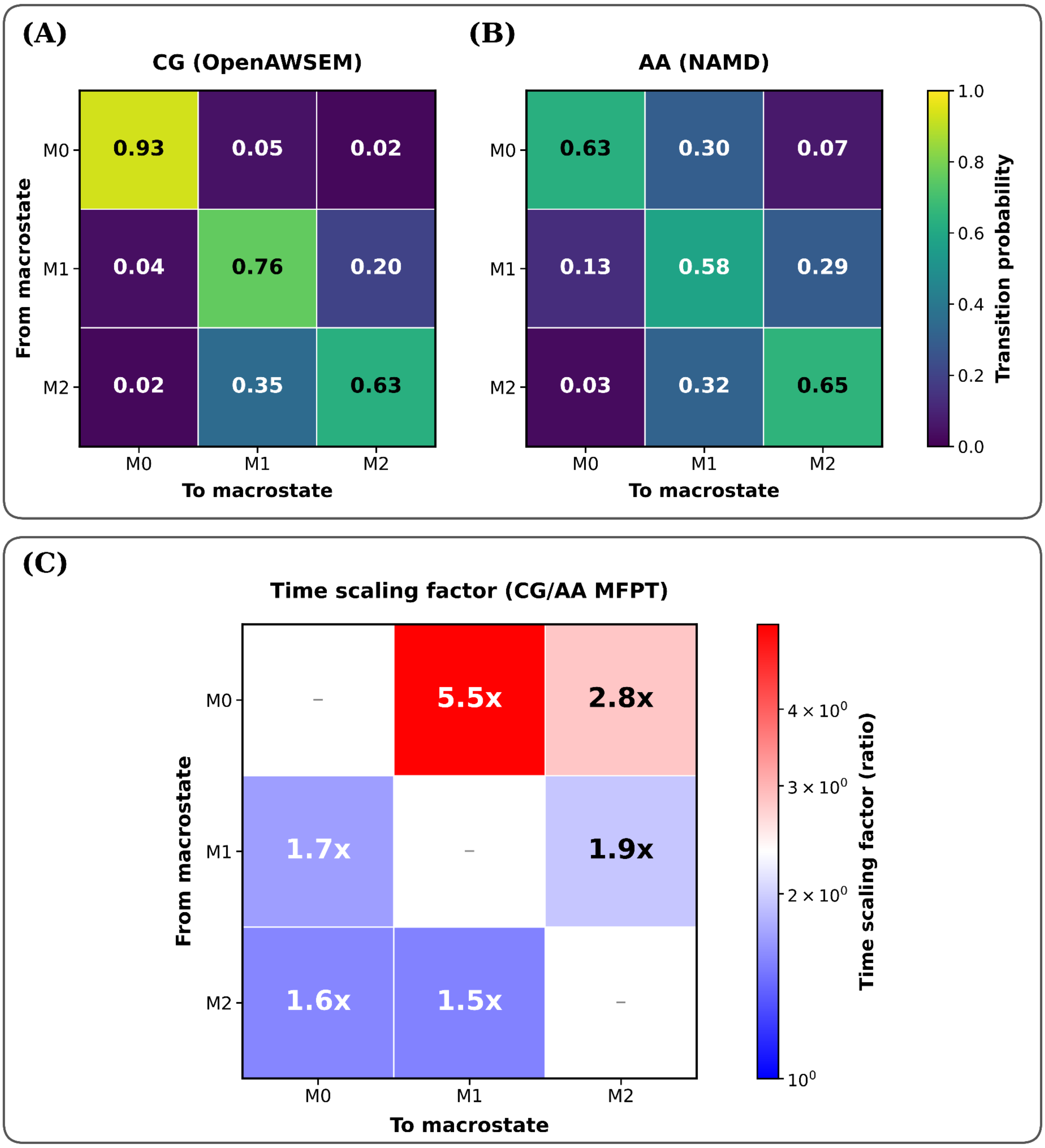


**Figure S11. Macrostate transition probabilities and kinetic scaling between the CG and AA models.**

(A, B) Transition probability matrices between the three PCCA+ macrostates (M0–M2) at the respective MSM lag time for (A) the coarse-grained (CG, OpenAWSEM) model and (B) the all-atom (AA, NAMD) model. Each entry gives the probability of moving from the macrostate in the row to the macrostate in the column, so each row sums to 1 and the diagonal entries are the stay probabilities. (C) Time scaling factor, defined as the ratio of the mean first-passage time (MFPT) in the CG model to that in the AA model for each pair of macrostates.

**Table S2. Details of Simulation Data Collection and Path modeling for the S-shaped fibril.**

| S-shape fibril | Mode | 0 | 1 | 2 | 3 | 4 | 5 | 6 | 7 | 8 | 9 |
|---|---|---|---|---|---|---|---|---|---|---|---|
| Order parameter ($P_2$) | **Para.** | 0-138 | - | - | 0-153 | 0-90 | 0-100 | - | 0-100 | 0-100 | 51-100 |
| | **Inter.** | - | - | - | - | - | - | - | - | - | - |
| | **Perp** | 139-154 | 0-152 | 0-154 | - | 91-152 | - | - | - | - | 0-50 |
| Diffusion coefficient | **Para.** | 85-137 (frame) | - | - | 15-153 | 55-106 | 15-100 | - | 55-100 | 15-100 | 0-70 |
| | **Inter.** | - | - | - | - | - | - | - | - | - | - |
| | **Perp.** | 140-154 | 15-152 | 15-154<br>87-106 | - | 106-88 | - | - | - | 4-100 | 79-98 |

[a] represents the calculation performed on the frame.

[b] Second, represents the second segment of trajectory exhibiting unusual $P_2$ values between frames.

**Table S1.** Diffusion coefficient of the monomer on the fibril surface from all-atom simulation.

| U-shape/ Time segment | All-atom<br>D = a x $10^{-8}$ $cm^2$/sec | Coarse-grained<br>D = a x $10^{-6}$ $cm^2$/sec |
| --- | --- | --- |
| 5-30 | 1.80 ± 0.43 | 5.6 ± 0.25 |
| 30-55 | -5.25± 0.12 | 2.90 ± 0.33 |
| 55-80 | -2.4 ± 0.13 | 2.5 ± 0.17 |
| 80-105 | 1.93 ± 0.06 | 1.09 ± 0.13 |
| 130-155 | 2.9 ± 0.04 | 3.49 ± 0.26 |
| 155-180 | 2.8 ± 0.05 | 2.97 ± 0.09 |
| 180-205 | 0.44 ± 0.08 | 0.97 ± 0.16 |
| 205-230 | 0.33 ± 0.06 | 0.18 ± 0.26 |
| 325-350 | 0.21 ± 0.01 | 0.64 ± 0.20 |
